# Task performance predicts the substitution of feedforward by feedback drive in visual cortex

**DOI:** 10.64898/2026.12.01.770625

**Authors:** Morgane M. Roth, Andreas J. Keller

## Abstract

Experience and learning shape how we process sensory information throughout life. In the visual system, this processing involves feedforward circuits, which convey information directly from the environment, and feedback circuits, which convey contextual information indirectly to predict feedforward input according to an internal model of the environment. These predictions improve with learning, but how learning changes the contributions of feedforward and feedback circuits to sensory responses and perception remains unclear. Here we show that, after mice learn a visual discrimination task, feedback from higher visual areas substitutes for feedforward input in driving responses in primary visual cortex. This shift is predicted by task performance and is reduced in mice that are trained but fail to learn, indicating that it reflects learning rather than stimulus exposure. It is specific to the reward-associated stimulus feature, even when embedded in natural scenes, and responses to scenes that engage both circuits come to resemble feedback-driven rather than feedforward-driven responses. Finally, silencing each circuit during the task shows that perception of the rewarded stimulus increasingly depends on feedback and decreasingly on feedforward circuits. Cortical feedback circuits thus dominate sensory responses and perception in the experienced animal and could be the primary target of learning-dependent circuit restructuring. Through learning, feedback circuits may be key in maintaining a stable yet increasingly internally driven perception of the environment.

## INTRODUCTION

Interpreting and anticipating sensory information enable us to navigate and make sense of a complex world. Hermann von Helmholtz proposed that perception is an unconscious inference about the causes of sensory signals, based on prior experience (Helmholtz, 1867). This idea evolved into modern predictive coding and probabilistic theories, which suggest that perception is based on a learned and constantly updated internal model of the environment (Friston, 2005; Keller and Mrsic-Flogel, 2018; Körding and Wolpert, 2004; Rao and Ballard, 1999; Spratling, 2017, 2010). In these theories, perception relies on the interplay of two distinct information streams: feedforward circuits, which provide direct sensory input, and feedback circuits, which provide predictions based on the internal model.

Consistent with this view, learning changes the two streams in opposite directions. Feedforward input to visual cortex, including responses in layer 4 (the main target of feedforward input), typically decreases as stimuli become expected (Kim et al., 2020; Makino and Komiyama, 2015), whereas the activity of feedback projections to primary sensory areas consistently increases (Kwon et al., 2016; Letzkus et al., 2011; Makino and Komiyama, 2015). However, the activity of these inputs does not reveal how much each stream contributes to the sensory responses of its target neurons, and how the two opposing streams are integrated within layer 2/3 neurons remains poorly understood. Despite the increase in feedback activity, the activity of layer 2/3 neurons can still decrease alongside feedforward input (Makino and Komiyama, 2015) or, under specific conditions, remain stable or increase (Chen et al., 2014; Fiser et al., 2016; Furutachi et al., 2024; Kim et al., 2020; Seignette et al., 2024). Because feedback is traditionally viewed as modulatory, its increased activity is generally assumed to scale sensory responses that remain fundamentally driven by feedforward input (Angelucci et al., 2017; Briggs, 2020). However, feedback can also drive sensory responses: stimulation of the visual surround alone evokes responses in neurons of the visual cortex, revealing a second receptive field that is generated by feedback circuits and is distinct from the classical feedforward receptive field (Fişek et al., 2023a; Keller et al., 2020b). Moreover, contextual signalling from the visual surround can be enhanced by experience (Pecka et al., 2014; Seignette et al., 2024) and by reward association (Crist et al., 2001; Seignette et al., 2026).

At the same time, learning-induced changes can be highly specific, for example in orientation space and for task-relevant stimuli (Khan et al., 2018; Poort et al., 2022, 2015), and cortical feedback itself can be strongly feature selective (Keller et al., 2020b; Marques et al., 2018). This raises the possibility that, with learning, feedback circuits do not merely amplify cortical responses in a general manner but selectively substitute for feedforward circuits in driving sensory responses. Testing this possibility requires isolating the contributions of the two streams to the responses of individual neurons. Here, we use the distinct feedforward and feedback receptive fields of neurons in primary visual cortex to directly quantify how the contributions of the two streams change within the same neurons with learning, and we silence each stream during behaviour to test the consequences of these changes for perception.

## RESULTS

### Task performance predicts the shift from feedforward- to feedback-driven sensory responses

To estimate the impact of learning on cortical processing, we trained head-fixed mice on an orientation discrimination task in a virtual corridor (**Figure 1a**; see **Methods**). After a general corridor segment, a grating of either the rewarded or the non-rewarded orientation (the relevant orientations) appeared at a fixed retinotopic location. The grating was centred on the receptive fields of the recorded neurons and was large enough (50°) to cover both their feedforward and feedback receptive fields (Keller et al., 2020b). Throughout learning, we used two-photon calcium imaging to chronically record the activity of the same neurons in primary visual cortex (V1) of mice that learned the task (**Figure 1b**; performance criterion: dʹ > 1.5). Consistent with the gradual decrease in responses with repeated visual exposure (Kim et al., 2020; Makino and Komiyama, 2015), the neuronal responses to the relevant gratings decreased markedly over the course of learning (first versus last session: 46 ± 5% reduction; mean ± s.e.m.; 14 mice; **Figure 1b,c**; see **Methods**).

**Figure 1.**
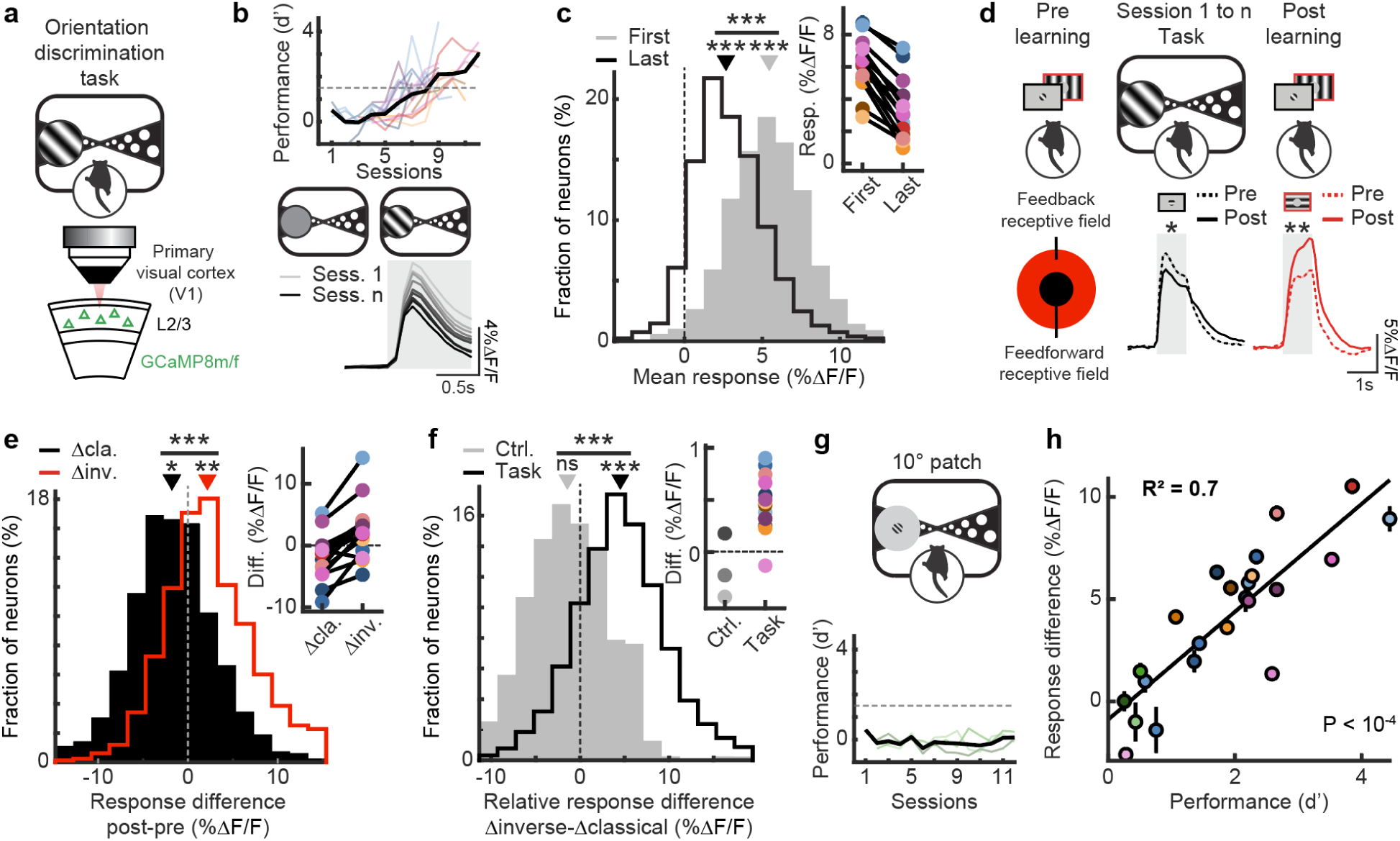
| Task performance predicts the shift from feedforward-to feedback-driven sensory responses. **a**, Experimental configuration. Top, head-fixed mouse learning an orientation discrimination task in a virtual corridor. Bottom, two-photon calcium imaging of layer 2/3 neurons in primary visual cortex (V1) expressing GCaMP8m or GCaMP8f. **b**, Top, task performance (dʹ) across training sessions for individual mice (coloured lines) and their average (black line). Dashed line, performance criterion (dʹ = 1.5). Bottom, population-averaged calcium traces of V1 neurons aligned to the appearance of the 50° grating of the relevant (rewarded or non-rewarded) orientations (grey shading), from the first (light grey) to the last (black) training session (4,479 neurons in 14 mice). **c**, Mean response to the relevant gratings during the first (grey) and the last (black) training session (same neurons as in **b**). Triangles, medians; vertical dotted line, 0. Inset, population-averaged responses for each mouse. Hierarchical bootstrap. **d**, Top, experimental paradigm. Visual response properties of V1 neurons were measured outside the task, before and after learning. Bottom left, schematic of the feedforward (black) and feedback (red) receptive fields. Bottom right, population-averaged calcium traces before (dotted line) and after (solid line) learning in response to a 20° classical (black) or a 20° inverse (red) stimulus of the rewarded orientation (grey shading, stimulus presentation; 4,042 neurons in 14 mice). Hierarchical bootstrap. **e**, Difference between post- and pre-learning responses of each neuron to classical (Δcla., black) and inverse (Δinv., red) stimuli (same neurons as in **d**). Triangles, medians; vertical dotted line, 0. Inset, population-averaged differences for each mouse. Hierarchical bootstrap. **f**, Difference between the response changes to inverse and classical stimuli (Δinverse − Δclassical) for mice that learned the task (black; same neurons as in **d**) and for control mice (grey; 394 neurons in 3 mice). Same conventions as in **e**. **g**, Top, mice were trained with a 10° grating patch covering only the feedforward receptive field of the recorded neurons. Bottom, task performance across sessions for individual mice (green lines) and their average (black line; 3 mice). Dashed line, performance criterion (dʹ = 1.5). **h**, Relative increase in feedback-driven responses (Δinverse at the rewarded orientation − Δclassical at the orthogonal orientation; see **Methods**) as a function of task performance. Each data point represents one mouse (mean ± s.e.m. across neurons; 23 mice from all cohorts exposed to the task). Black line, linear regression (R^2^ = 0.7; Pearson correlation).

The decrease in grating responses in experienced mice could be due either to changes in visual processing with learning or simply to differences in behavioural state, including attention or locomotion (Gilbert and Li, 2013; Ito and Gilbert, 1999; Niell and Stryker, 2010). To minimize the impact of behaviour on our measurements, we mapped the feedforward and feedback receptive fields of V1 neurons outside the task, before and after learning (**Figure 1d**, top), excluding trials during which the mice were mostly running (see **Methods**). We quantified the difference between the post- and pre-learning responses of individual neurons to two stimuli (**Figure 1d**, bottom): a 20° classical stimulus, which robustly activates feedforward circuits while minimizing the co-activation of feedback circuits, and a 20° inverse stimulus, which on average robustly engages feedback circuits while minimizing the co-activation of feedforward circuits (Keller et al., 2020b) (**Supplementary Figure 1**). Neuronal responses to the inverse stimulus increased (Δinverse = 3% ΔF/F), whereas responses to the classical stimulus decreased (Δclassical = −2% ΔF/F; **Figure 1d,e**). To test whether these changes depend on learning, we next compared the learning cohort with a control cohort, which underwent the same procedures but was not exposed to the orientation discrimination task (see **Methods**). In these experiments, we quantified, for each neuron, the difference between the response changes to inverse and classical stimuli (“Δinverse − Δclassical”; see **Methods**), measured before and after all learning or control sessions. In contrast to the control cohort, neurons recorded in the learning cohort showed an increase in responses to inverse relative to classical stimuli after learning (**Figure 1f**). Responses to inverse alone also increased more than in controls (**Supplementary Figure 2a–d**). These results suggest that, after learning, neuronal responses are increasingly driven by feedback circuits.

We then hypothesized that the mice’s performance would depend on whether the task stimulus engages feedback circuits. To test this, we trained mice with a task stimulus that was small enough to cover only the feedforward receptive fields of the recorded neurons (stimulus size: 10°; average feedforward receptive field size: 13.2 ± 0.1°; average feedback receptive field size: 25 ± 0.2°; note that for retinotopically offset neurons, a small stimulus presented in the surround of a neuron’s receptive field does not activate the feedback receptive field (Keller et al., 2020b)). Despite an identical training protocol (see **Methods**), the mice of this small-patch cohort did not learn the task (**Figure 1g**). To reduce the difficulty of the task, we increased the size of the grating to 20° (**Supplementary Figure 2e**, bottom). Even after an additional 16 days of training, performance did not improve (**Supplementary Figure 2f**). However, mice that had learned the task with the 50° grating discriminated the 20° grating patch above chance, although less well than the training stimulus (**Supplementary Figure 3a**). Conversely, when tested with a 20° inverse grating (50° outer diameter), which differs from the training stimulus and leaves the feedforward receptive field unstimulated, these mice performed as well as with the 50° grating (**Supplementary Figure 3b**). We then quantified the response changes of the 20° classical and inverse stimuli in the cohort trained with small-patch stimuli (**Supplementary Figure 2g**). We found no shift towards feedback-driven responses in contrast to mice that learned the task, similar to the control cohort (**Supplementary Figure 2h**). Similarly, mice that were trained with the 50° grating but did not reach the performance criterion within the training period (dʹ < 1.5) showed a smaller shift towards feedback-driven responses than mice that learned the task (**Supplementary Figure 2i–l**). Thus, exposure to the task stimulus alone is not sufficient to drive this restructuring. Together, these results suggest that the shift towards feedback-driven responses depends on successful learning rather than on training itself, and that the orientation discrimination task is more difficult to learn when the task stimulus does not cover the feedback receptive field, consistent with the idea that feedback circuits are central to learning.

Our findings demonstrate that, in mice that learned the task, feedforward drive decreases while feedback drive increases. Is task performance a predictor of the relative increase in feedback drive? To address this, we plotted, for each mouse from all our experimental cohorts, the relative increase in feedback-driven responses (“Δinverse − Δclassical”) against task performance. We found a strong correlation between task performance and the shift towards feedback-driven responses to the rewarded grating (**Figure 1h**; R^2^ = 0.7; see **Methods**). Hence, the better the task performance, the more feedback circuits dominate.

### Feedback-driven responses are specifically enhanced for the rewarded orientation after learning

Does the increase in feedback drive contribute to the known orientation-specific changes in V1 neurons with learning, such as the enhanced representation of the relevant orientations (Corbo et al., 2022; Henschke et al., 2020; Poort et al., 2022, 2015)? We mapped the orientation tuning of the feedforward and feedback receptive fields with stimuli drifting in eight directions, before and after learning (**Figure 2a**). Responses to inverse stimuli increased with learning only at the rewarded orientation and not at the non-rewarded orientation (45° away; **Figure 2b**), whereas they decreased at the orthogonal orientations. This orientation specificity was restricted to the feedback-associated inverse stimuli: responses to the feedforward-associated classical stimuli decreased at all orientations (**Figure 2b**).

**Figure 2.**
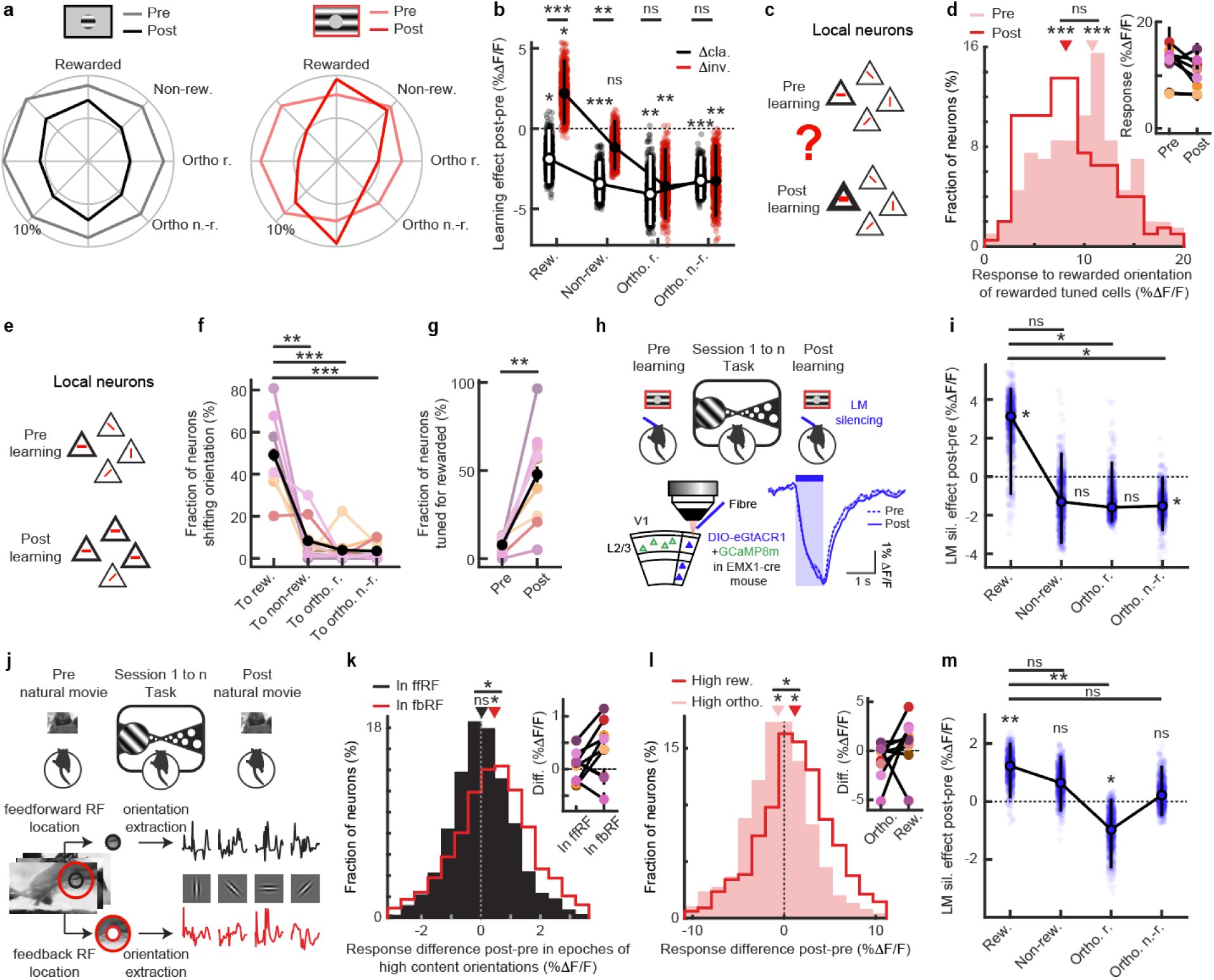
| Feedback-driven sensory responses are specifically enhanced for the rewarded orientation after learning. **a**, Population-averaged responses of V1 neurons to 20° classical (left) and 20° inverse (right) stimuli drifting in eight directions, before (light lines) and after (dark lines) learning, measured outside the task. Directions are plotted relative to the rewarded orientation (Non-rew., non-rewarded orientation; Ortho r. and Ortho n.-r., orientations orthogonal to the rewarded and to the non-rewarded orientation, respectively; 2,797 neurons in 9 mice). Scale, 10% ΔF/F. **b**, Learning-induced response change (post − pre) to classical (Δcla., black) and inverse (Δinv., red) stimuli at each orientation (same neurons as in **a**). Dots, 1,000 hierarchical bootstrap samples of the population mean; circles and error bars, mean and 95% confidence interval. Stars next to the data, change versus 0; stars above horizontal bars, Δinverse versus Δclassical. Hierarchical bootstrap. **c**, First hypothesis: neurons whose feedback receptive field is tuned to the rewarded orientation before learning increase their responses. Triangles represent neurons, the red lines inside the triangles their preferred orientation, and the thickness of the outline their response amplitude. **d**, Responses to the inverse stimulus of the rewarded orientation before (shaded) and after (line) learning, for neurons whose feedback receptive field was tuned to the rewarded orientation before learning (200 neurons in 8 mice). Triangles, medians. Inset, population-averaged responses for each mouse. Hierarchical bootstrap. **e**, Second hypothesis: neurons tuned to other orientations shift the tuning of their feedback receptive field towards the rewarded orientation. Same conventions as in **c**. **f**, Fraction of orientation-tuned neurons that shifted the preferred orientation of their feedback receptive field towards each orientation after learning (9 mice). Coloured dots, individual mice; black dots, mean across mice. Two-sided paired t-test against the rewarded orientation. **g**, Fraction of neurons with a feedback receptive field tuned to the rewarded orientation before and after learning. Same conventions as in **f**. **h**, Top, experimental paradigm. Responses to inverse stimuli were measured with and without silencing of the latero-medial higher visual area (LM), before and after learning. Bottom left, conditional expression of an inhibitory opsin (eGtACR1) and GCaMP8m in LM of EMX1-Cre mice, and of GCaMP8m in V1. Light was delivered through an optical fibre placed above LM. Bottom right, population-averaged calcium traces of LM neurons aligned to light onset (blue shading) before (dotted line) and after (solid line) learning. **i**, Learning-induced change (post − pre) in the effect of LM silencing (control − silencing) on responses to inverse stimuli of each orientation (252 neurons responsive to the inverse stimulus before and after learning, 7 mice). Positive values indicate a stronger response reduction upon LM silencing after learning. Dots and error bars as in **b**. Stars next to the data, change versus 0; stars above horizontal bars, rewarded versus other orientations. Hierarchical bootstrap. **j**, Top, experimental paradigm. Responses to natural movies were measured before and after learning. Bottom, for each neuron and each movie frame, the orientation content was extracted in the visual space corresponding to its feedforward receptive field (black; 20° disc) or its feedback receptive field (red; 50° annulus with 20° inner diameter; see **Methods**). **k**, Spatial specificity. Learning-induced response change (post − pre) during movie epochs with high orientation content relative to epochs of low content) in the feedforward (ffRF, black) or the feedback (fbRF, red) receptive field (2,184 neurons in 9 mice). Triangles, medians; vertical dotted line, 0. Inset, population-averaged differences for each mouse. Hierarchical bootstrap. **l**, Feature specificity. Learning-induced response change during movie epochs with high rewarded-orientation content (red) or high orthogonal-orientation content (light red) in the feedback receptive field (same neurons as in **k**). Same conventions as in **k**. **m**, Learning-induced change in the effect of LM silencing on natural-movie responses during epochs with high content of each orientation in the feedback receptive field (1,725 neurons in 7 mice). Same conventions as in **i**.

We next investigated which neurons contribute to this orientation-specific increase in feedback-driven responses. The increased responses to the rewarded inverse stimulus could be explained by neurons that are tuned to the rewarded orientation and further increase their responses. Alternatively, neurons tuned to other orientations could shift their tuning towards the rewarded orientation. To test the first possibility (**Figure 2c**), we quantified, before and after learning, the response amplitudes of neurons whose feedback receptive field was tuned to the rewarded orientation before learning. The responses of these neurons did not increase (**Figure 2d**). To test the second possibility (**Figure 2e**), we quantified the proportion of tuned neurons that shifted their tuning towards each orientation after learning. More neurons shifted the tuning of their feedback receptive field towards the rewarded orientation than towards any other orientation (**Figure 2f**). This retuning was weaker and less consistent for classical stimuli but present for full-field gratings (**Supplementary Figure 4**). The shift in inverse tuning increased the fraction of neurons tuned to the rewarded orientation from 7.8 ± 0.8% to 47.8 ± 4.4% (**Figure 2g**), while the fraction of tuned neurons increased from 45.0 ± 3.5% to 69.2 ± 4.2%. Thus, learning enhances feedback-driven responses in V1 by selectively shifting the tuning of neurons towards the rewarded orientation while partially maintaining the responses to the non-rewarded orientation (**Figure 2b**).

Does the learning-induced increase in feedback-driven responses depend on input from higher visual areas? To address this, we silenced the latero-medial higher visual area (LM) before and after learning, as it plays a central role in driving inverse responses (Fişek et al., 2023b; Keller et al., 2020b) (**Supplementary Figure 1**). We expressed an inhibitory opsin and a calcium indicator in excitatory neurons of LM (**Figure 2h**; see **Methods**). This approach allowed us to robustly inhibit LM neurons through an optical fibre placed above the area (**Supplementary Figure 5a,b**), with the same magnitude of inhibition before and after learning (**Figure 2h**; **Supplementary Figure 5c,d**). In addition, we expressed a calcium indicator in V1 neurons to estimate the impact of LM inhibition on V1 responses (**Figure 2h**). To estimate the feedback dependence of the responses to inverse stimuli at each orientation, we quantified the reduction in these responses upon LM silencing, before and after learning. Before learning, LM silencing reduced the responses to inverse stimuli averaged over orientations (**Supplementary Figure 6**). After learning, however, only the responses to the rewarded orientation depended most strongly on LM. Feedback dependence increased specifically for the rewarded orientation, whereas it did not change, or decreased, for the other orientations (**Figure 2i**). In addition, the increase in LM dependence was restricted to neurons that shifted their preferred orientation towards the rewarded orientation, indicating that LM contributes to the retuning of neurons in V1 after learning (**Supplementary Figure 7**).

We observed an orientation-specific shift of the feedback-driven responses when we measured the responses to classical and inverse stimuli, which engage feedforward and feedback circuits separately (**Figures 1** and **2a–i**). However, vision generally engages feedforward and feedback circuits simultaneously, leading to antagonistic (Angelucci et al., 2017; Keller et al., 2020b) or synergistic interactions (Fişek et al., 2023b; Keller et al., 2020a; Kirchberger et al., 2023, 2021). Because the feedforward and feedback receptive fields interact non-linearly, it is unclear whether responses to natural stimuli that cover both receptive fields also become increasingly dependent on feedback after learning, and whether they do so in an orientation-specific manner. We therefore quantified how learning the orientation discrimination task affects the responses to natural movies, taking into account the orientation content of the movie in the feedforward and feedback receptive fields (**Figure 2j**). For each neuron and each frame of the movie, we quantified the orientation content in the region of visual space that corresponded to the neuron’s feedforward receptive field (20° patch) or to its feedback receptive field (50° annulus with a 20° inner diameter; **Figure 2j; Supplementary Figure 8a**; see **Methods**). The learning-induced change in responses was larger during epochs of high orientation content in the feedback receptive field than in the feedforward receptive field (**Figure 2k**). Thus, the effect of learning generalized to natural movies and was spatially specific to the feedback receptive field. It was also feature specific: within the feedback receptive field, the learning-induced change in responses was larger during epochs of high rewarded-orientation content than during epochs of high orthogonal-orientation content (**Figure 2l**).

We then reasoned that, after learning, LM inhibition should have a stronger impact on the responses during epochs of high rewarded-orientation content than during epochs of high orthogonal-orientation content. To test this, we presented the natural movie with and without LM inhibition, before and after learning (**Figure 2m**). While the feedback dependence did not change on average (**Supplementary Figure 8b**), it increased only for the rewarded orientation (**Figure 2m**), as observed with inverse gratings (**Figure 2i**). In conclusion, the contributions of feedforward and feedback circuits to the processing of natural movies change with learning in a feature-specific manner. The stimulus-specific restructuring induced by learning thus generalizes to natural movies, even though the mice were trained with gratings. Our results show that feedforward-driven responses decrease (**Figure 2a,b**), whereas feedback-driven responses are maintained but shift their tuning towards the rewarded orientation (**Figure 2f,g**), and that the higher visual area LM conributes to this shift(**Figure 2i,m**).

Does this increase in feedback drive change the visual response profile to natural stimuli? To address this, we selected two subpopulations of neurons based on whether their visual responses increased their feedback dependence (25% of neurons), or did not change their feedback dependence after learning (51% of neurons; see **Methods**; **Supplementary Figure 8c**). While neurons with a stable feedback dependence decreased their responses to the natural movies, those that increased their feedback dependence maintained their response strength (**Supplementary Figure 8d**), thus effectively counteracting the response decrease upon repeated visual exposure. The correlation between pre- and post-learning responses did not differ between the two subpopulations (**Supplementary Figure 8e**), suggesting that neurons with a stable and with an increasing feedback dependence changed their response profile to natural stimuli to a similar extent.

We next asked whether LM scales responses through a stimulus-specific gain control in the visual system (Fu et al., 2014; Olsen et al., 2012; Wilson et al., 2012; Zhang et al., 2014) (multiplicative effect), with a decreased gain for feedforward and an increased gain for feedback circuits upon learning. An alternative is that feedback drive substitutes for feedforward drive (additive effect) (**Supplementary Figure 8f**). To address this, we defined two subpopulations of neurons, those that have a negative response to a full-field grating and those that have a positive response (**Supplementary Figure 8f**; see **Methods**). We quantified the impact of LM inhibition by computing the population-averaged response difference with and without inhibition (**Supplementary Figure 8f,g**). After learning, LM silencing reduced the responses of both populations (**Supplementary Figure 8g**), consistent with the hypothesis that LM has an additive rather than a multiplicative effect on V1 responses.

### Feedback substitutes for feedforward circuits in driving responses to full-field stimuli after learning

So far, we either probed feedforward and feedback drive separately, using classical and inverse stimuli, or inferred their contributions from the orientation content of natural movies. If feedback substitutes for feedforward circuits in driving sensory responses, responses to full-field stimuli, which stimulate both receptive fields together, should increasingly resemble feedback-driven responses and decreasingly resemble feedforward-driven responses. To test this, we first compared the direction tuning of V1 neurons to classical, inverse and full-field gratings before and after learning. In an example neuron, the full-field tuning was more closely aligned with the classical tuning before learning, and with the inverse tuning after learning (**Figure 3a**). Accordingly, across the eight directions tested, the learning-induced changes in the full-field response of this neuron followed the changes in its inverse response, but not those in its classical response (**Figure 3b**). The same held across the population: changes in full-field responses scaled with changes in inverse responses, but only weakly with changes in classical responses (**Figure 3c**, left), resulting in a steeper slope for inverse than for classical stimuli (**Figure 3c**, right). Consistent with this, the tuning of the full-field response of individual neurons became more correlated with their inverse tuning than with their classical tuning after learning (**Figure 3d**). Thus, with learning, responses to full-field gratings are increasingly dominated by the feedback rather than the feedforward receptive field.

**Figure 3.**
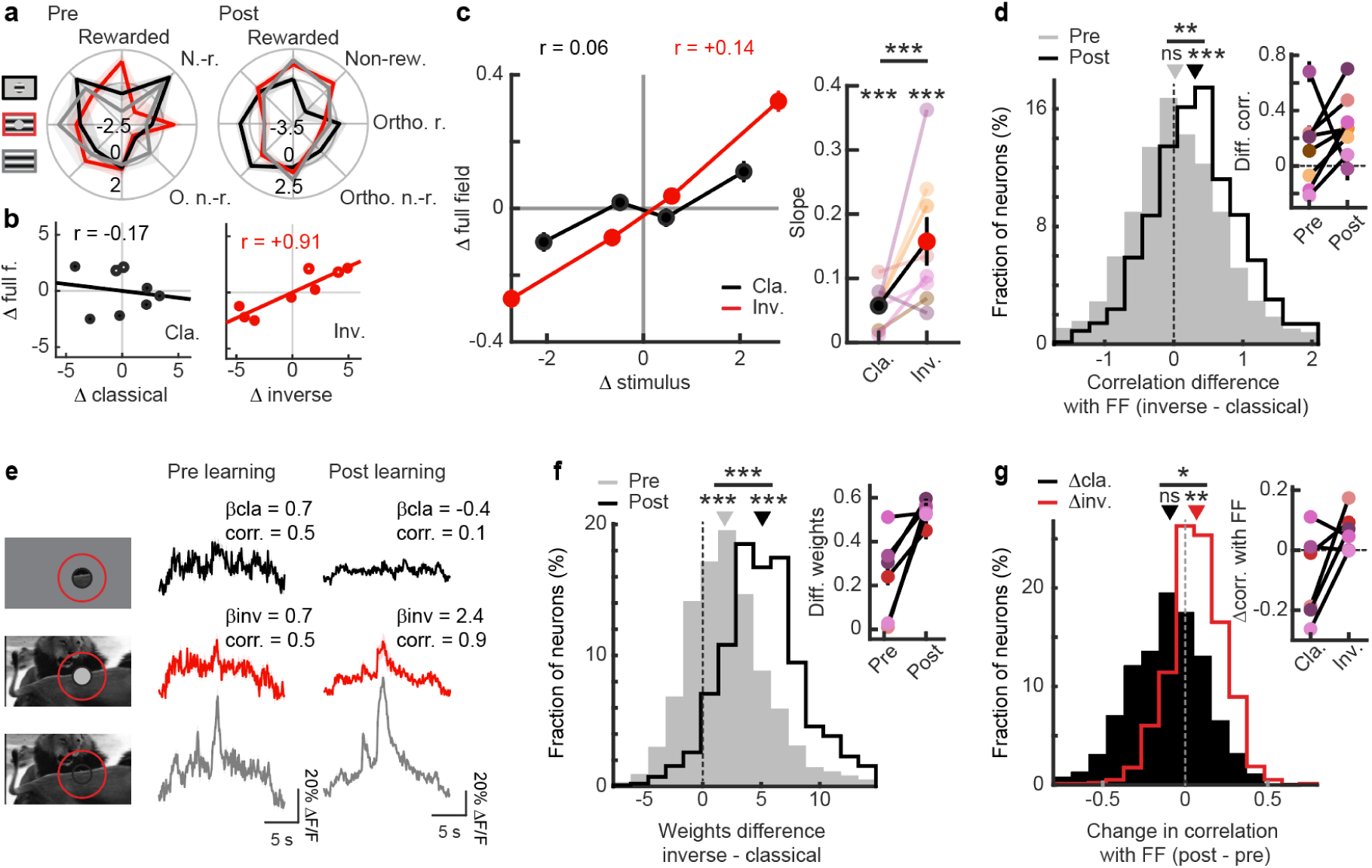
| Feedback substitutes for feedforward circuits in driving responses to full-field stimuli after learning. **a**, Direction tuning of an example V1 neuron to 20° classical (black), 20° inverse (red) and full-field (grey) gratings before (left) and after (right) learning, plotted relative to the rewarded orientation. Tuning curves are z-scored across directions for each stimulus and session (dashed circle, z = 0); shading, bootstrap s.e.m. **b**, Learning-induced change in the full-field response (Δ full f.) of the same neuron as a function of the change in its response to the classical (left, black) or inverse (right, red) stimulus. Each data point represents one of the eight directions; lines, linear regression; r, Pearson correlation coefficient. **c**, Left, same as **b** for the population (2,104 neurons in 8 mice): changes of all neurons and directions after removal of the gain component and of the change shared by the neurons of each mouse, binned into quartiles of Δ stimulus (see **Methods**). Right, slope of this relationship for classical (Cla.) and inverse (Inv.) stimuli. Coloured dots, individual mice; black and red dots, mean across mice. Hierarchical bootstrap. **d**, Difference between the correlation (Fisher z) of the full-field tuning with the inverse tuning and that with the classical tuning for each neuron, before (grey) and after (black) learning (same neurons as in **c**). Triangles, medians; vertical dotted line, 0. Inset, population-averaged differences for each mouse. Hierarchical bootstrap. **e**, Left, classical-masked (top), inverse-masked (middle) and full-field (bottom) natural movie; circles indicate the receptive field region. Right, trial-averaged responses of an example V1 neuron to each movie before and after learning. β, weight of the masked response in a linear regression of the full-field response; corr., correlation coefficient between the masked and the full-field response. **f**, Difference between the regression weights of the inverse-masked and the classical-masked responses, before (grey) and after (black) learning (962 neurons in 6 mice). Triangles, medians; vertical dotted line, 0. Inset, population-averaged differences for each mouse. Hierarchical bootstrap. **g**, Learning-induced change (post − pre) in the correlation of the full-field response with the classical-masked (Δcla., black) or the inverse-masked (Δinv., red) response (same neurons as in **f**). Same conventions as in **f**.

We next asked whether this also applies to natural scenes, in which the two receptive fields receive different visual input. To address this, we compared neuronal responses to full-field natural movies with responses to the same movies masked to cover only the feedforward receptive field (classical-masked) or only the feedback receptive field (inverse-masked; **Figure 3e**, left; see **Methods**). In an example neuron, the full-field response before learning resembled the responses to both the classical-masked and the inverse-masked movie. After learning, it closely followed the response to the inverse-masked movie (**Figure 3e**, right). To quantify this for every neuron, we modelled the full-field response as a linear weighted sum of the responses to the classical-masked and inverse-masked movies. With learning, the weight of the inverse-masked response increased relative to that of the classical-masked response (**Figure 3f**). Because the two regression weights are estimated jointly and depend on response amplitude, we also computed the correlation of the full-field response with each masked response separately. With learning, the correlation with the inverse-masked response increased, both on its own and relative to that with the classical-masked response (**Figure 3g**). Thus, the full-field response to natural movies becomes more similar to the feedback-driven response and less similar to the feedforward-driven response.

### Perception of the rewarded stimulus becomes increasingly dependent on feedback

Our results show that, with learning, visual processing in V1 becomes increasingly dependent on feedback circuits and decreasingly dependent on feedforward circuits (**Figures 1–3**), in particular for the rewarded stimulus (**Figure 2**). Does the mouse’s perception of the rewarded stimulus also become increasingly internally driven? To address this, we expressed an inhibitory opsin in LM (**Figure 4a**), with a similar magnitude of inhibition of visual responses to the task stimulus before and after learning (**Supplementary Figure 9a**). During task training, we silenced LM neurons on a subset of trials (see **Methods**). To test whether perception of the rewarded stimulus becomes increasingly dependent on feedback drive, we quantified the effect of LM silencing on the hit rate early in learning (1.5 < dʹ < 2.5) and late in learning (dʹ > 2.5; **Figure 4b**). LM silencing did not affect the hit rate early in learning, but decreased it late in learning (**Figure 4c**). This decrease was not accompanied by a decrease in the false alarm rate, and discrimination performance was therefore reduced (**Supplementary Figure 9b**). Thus, perception of the rewarded stimulus becomes increasingly dependent on LM with learning.

**Figure 4.**
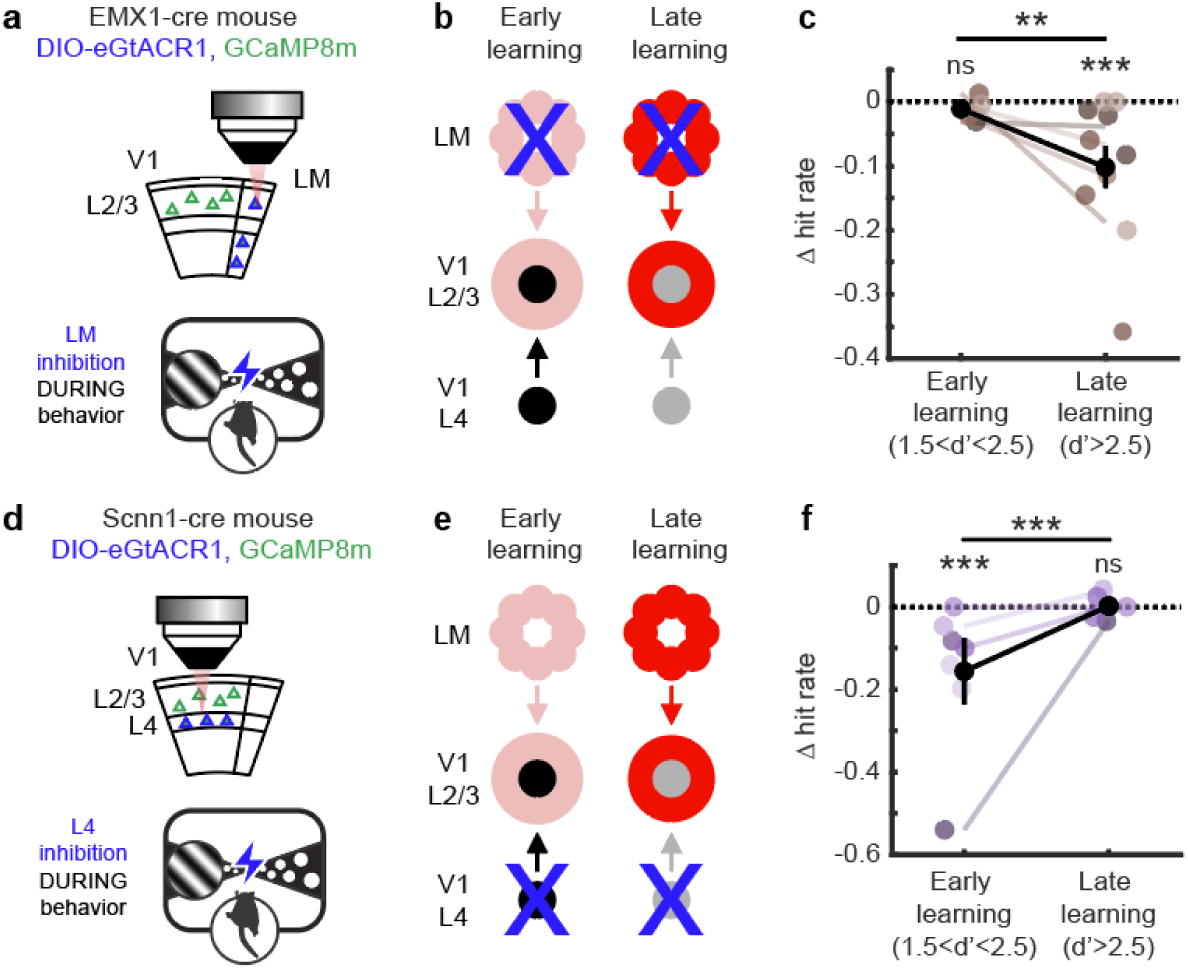
| Perception of the rewarded stimulus becomes increasingly dependent on feedback. **a**, Experimental configuration. Top, conditional expression of the inhibitory opsin eGtACR1 and of GCaMP8m in the higher visual area LM of EMX1-Cre mice. Bottom, LM was silenced on a subset of trials during the orientation discrimination task. **b**, Schematic of the experiment. LM was silenced (blue cross) early (1.5 < dʹ < 2.5) and late (dʹ > 2.5) in learning. Colour intensity illustrates the hypothesized contribution of feedforward (black, from layer 4) and feedback (red, from LM) drive to layer 2/3 responses at each stage. **c**, Change in hit rate upon LM silencing (silencing − control) early and late in learning. Coloured dots, individual session groups; coloured lines, mean of each mouse; black, mean ± s.e.m. across mice (4 mice). Horizontal dotted line, 0. Two-sided hierarchical bootstrap (mice, then session groups). **d**–**f**, Same as **a**–**c**, for the silencing of layer 4 neurons in V1 of Scnn1a-Cre mice (6 mice). The strength of silencing before and after learning is shown in Supplementary Figure 9a**,d**.

An alternative explanation for the increased effect of LM silencing on the hit rate is that perception becomes increasingly dependent on cortical processing in general (which relies on feedback), rather than increasingly internally driven. In that case, silencing feedforward input to V1 should impair perceptual choices at least as much late in learning as early in learning. If, instead, perception becomes increasingly internally driven, silencing feedforward input to V1 should have a smaller effect on perceptual choices late in learning than early in learning. To distinguish between these possibilities, we expressed an inhibitory opsin in layer 4 of V1, the main feedforward input layer (**Figure 4d**), with a similar magnitude of inhibition of visual responses to the task stimulus before and after learning (**Supplementary Figure 9d**). During task training, we silenced layer 4 neurons on a subset of trials, early and late in learning (**Figure 4e**; see **Methods**). In striking contrast to LM silencing, layer 4 silencing decreased the hit rate early in learning, but did not affect it late in learning (**Figure 4f**). Early in learning, the hit rate and the false alarm rate both decreased, leaving discrimination performance unchanged (**Supplementary Figure 9e**), consistent with an overall reduction in detection due to the reduced feedforward drive.

Silencing LM and silencing layer 4 thus had opposite, learning-stage-dependent effects on behaviour: early in learning, the hit rate for the rewarded stimulus depended on feedforward input from layer 4 of V1 but not on feedback from LM, whereas late in learning, silencing LM reduced it and silencing layer 4 did not. Notably, only LM silencing late in learning also reduced discrimination performance (dʹ), whereas layer 4 silencing early in learning lowered hit and false alarm rates alike. These effects did not reflect differences in the strength of silencing: the change in hit rate did not differ between session groups with below- and above-median silencing strength, and the observed early and late effects differed from those predicted from the change in silencing strength alone, for both LM and layer 4 (**Supplementary Figure 9c,f**). In conclusion, this double dissociation argues against a general change in sensitivity to cortical perturbation and indicates that, as learning progresses, perception of the rewarded stimulus relies less on feedforward drive and more on feedback from the higher visual area LM.

## DISCUSSION

Our results demonstrate that, with learning, feedback substitutes for feedforward input as the dominant drive of sensory responses in primary visual cortex (V1) and of the perception of the learned stimulus. Learning has been shown to increase the activity of top-down inputs to V1 relative to that of feedforward inputs (Makino and Komiyama, 2015). Crucially, by separating the two streams within the same neurons, we show that learning does not merely enhance a feedback modulation of responses that remain feedforward driven. Rather, feedforward-driven responses decrease while feedback-driven responses increase and are retuned, such that responses to full-field stimuli and natural scenes increasingly follow the feedback-driven component. The relative increase in feedback- over feedforward-driven responses correlates with task performance and is reduced in mice that are trained but do not learn, indicating that it reflects successful learning rather than exposure to the stimulus. Once acquired, however, the shift does not require ongoing engagement in the task: the relative increase in feedback drive persists outside the task. It is also highly feature specific: extending evidence that feedback to V1 is feature selective (Keller et al., 2020b; Marques et al., 2018), we find that learning retunes feedback-driven responses towards the reward-associated orientation, even when it is embedded in complex visual scenes. Finally, by silencing feedforward and feedback circuits separately during behaviour, we demonstrate that perception of the rewarded stimulus depends more on feedback and less on feedforward input. Together, these results indicate that perception becomes increasingly internally driven with learning.

Previous studies have highlighted the central role of the higher visual area LM in learning visual discrimination or detection tasks (Consorti et al., 2024; Jin and Glickfeld, 2020), as well as its dynamic feedback to V1 during task performance (Javadzadeh and Hofer, 2022). This is in line with our conclusion that feedback circuits are a primary target of learning-dependent circuit restructuring. Conversely, mice trained with small stimuli that mainly drive feedforward circuits did not learn the task. This suggests that the ability of a training stimulus to recruit feedback is critical for successful learning of orientation discrimination tasks, which depend on visual cortex (Glickfeld et al., 2013), and for the associated circuit plasticity. Consistent with this interpretation, the smallest stimuli used in the literature for orientation discrimination or closely related orientation-change tasks are around 25° (Glickfeld et al., 2013; Goldstein et al., 2022; Jin and Glickfeld, 2020; Wang et al., 2016; Wiesbrock et al., 2022; You (游文愷) and Mysore, 2022).

Silencing LM revealed that, after learning, feedback-driven responses to the rewarded orientation depend more strongly on this area than responses to the orthogonal orientation (**Figure 2i,m**). LM thus contributes to the shift in feedback receptive field tuning towards the rewarded orientation. However, LM is unlikely to be the only source of this reorganization. Feedback receptive fields are most strongly suppressed when several higher visual areas are silenced together (Keller et al., 2020b), and individual higher visual areas make both distributed and specialized contributions to visually guided behaviour (Jin and Glickfeld, 2020). Different areas may therefore shape distinct aspects of the learning-related changes we observe, such as the shift in orientation tuning and the increased similarity between feedback-driven and full-field responses. Disentangling these contributions will be an important next step. Importantly, our main conclusion does not depend on the identity of the source areas: because feedback receptive fields are generated by feedback (Keller et al., 2020b), their reorganization, and their growing weight in full-field responses, indicates that feedback circuits gain influence over V1 responses with learning.

The orientation-specific changes in feedback circuits that we observe are consistent with the specificity of perceptual learning reported in previous studies in terms of retinotopy, hemisphere and orientation (Crist et al., 2001; Gilbert et al., 2009; Guo et al., 2026; Li et al., 2004). In addition, we show that the effect of learning generalizes to other visual stimuli through an increase in feedback relative to feedforward drive, and that the magnitude of this increase is tightly linked to performance. In humans, psychophysical studies show that playing video games improves performance in unrelated visual tasks, which also points to a generalization of improved visual processing (Bavelier et al., 2011; Green and Bavelier, 2003). The substitution of feedforward input by feedback drive may also underlie sensory learning in humans. This would imply that adult human vision, shaped by continuous visual learning throughout life, is dominated by an internally driven perception of the environment.

The increasing dominance of feedback-driven responses with learning is in line with Helmholtz’s proposal that perception is an unconscious inference based on prior experience of sensory information (Helmholtz, 1867). Our results suggest how this experience enters perception: as an animal learns, what it has learned about a stimulus is incorporated into feedback circuits, which increasingly substitute for feedforward input in driving both the cortical representation and the perception of that stimulus. With experience, perception thus relies less on direct sensory input and more on an internal model of the world that is continuously updated through learning.

In all figures, traces and data points represent mean ± s.e.m. (shading and error bars, respectively), unless stated otherwise. Colours assigned to individual mice are kept throughout all figures. For all histograms, data points outside the plotted x-axis range are omitted. Significance: ns, not significant (P ≥ 0.05); *P < 0.05; **P < 0.01; ***P < 0.001. Hierarchical bootstrap tests resample mice and then neurons (see **Methods**). Exact P values, sidedness, and numbers of neurons and mice are listed in **Supplementary Table 1.**

## SUPPLEMENTARY FIGURES

**Supplementary Figure 1.**
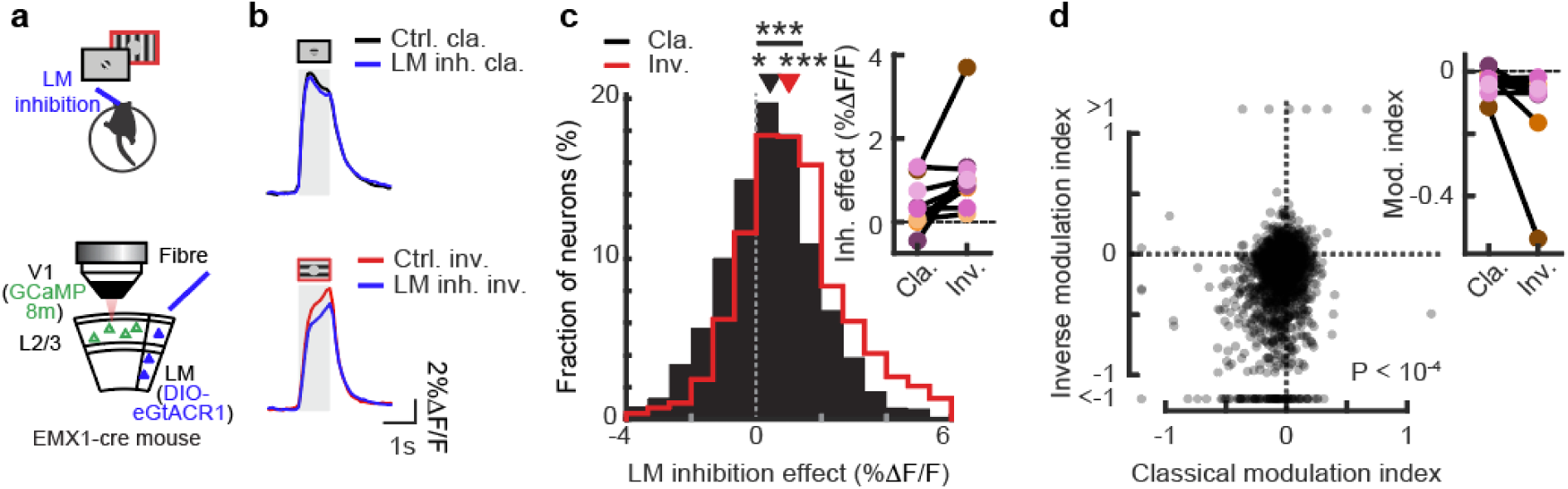
Inhibition of the higher visual area LM preferentially impacts the feedback receptive field (related to Figure 1). **a**, Experimental paradigm. Top, silencing of the latero-medial higher visual area (LM) while the mouse passively viewed visual stimuli. Bottom, two-photon calcium imaging of V1 neurons expressing GCaMP8m and silencing of LM neurons expressing eGtACR1 (EMX1-Cre mice) through an optical fibre. **b**, Population-averaged responses of V1 neurons to the classical (top) or inverse (bottom) stimulus of the size eliciting the largest response, with (blue) or without (black or red) LM silencing, before learning (neurons with a significant inverse response; 3,094 neurons in 9 mice; see **Methods**). **c**, Effect of LM silencing (control − silencing) on responses to classical (black) and inverse (red) stimuli (same neurons as in **b**). Triangles, medians; vertical dotted line, 0. Inset, population-averaged effects for each mouse. Hierarchical bootstrap. **d**, Modulation index of LM silencing for classical versus inverse responses of each neuron (same neurons as in **b**; values beyond ±1 are shown at the axis limits). Inset, population-averaged modulation indices for each mouse. Hierarchical bootstrap.

**Supplementary Figure 2.**
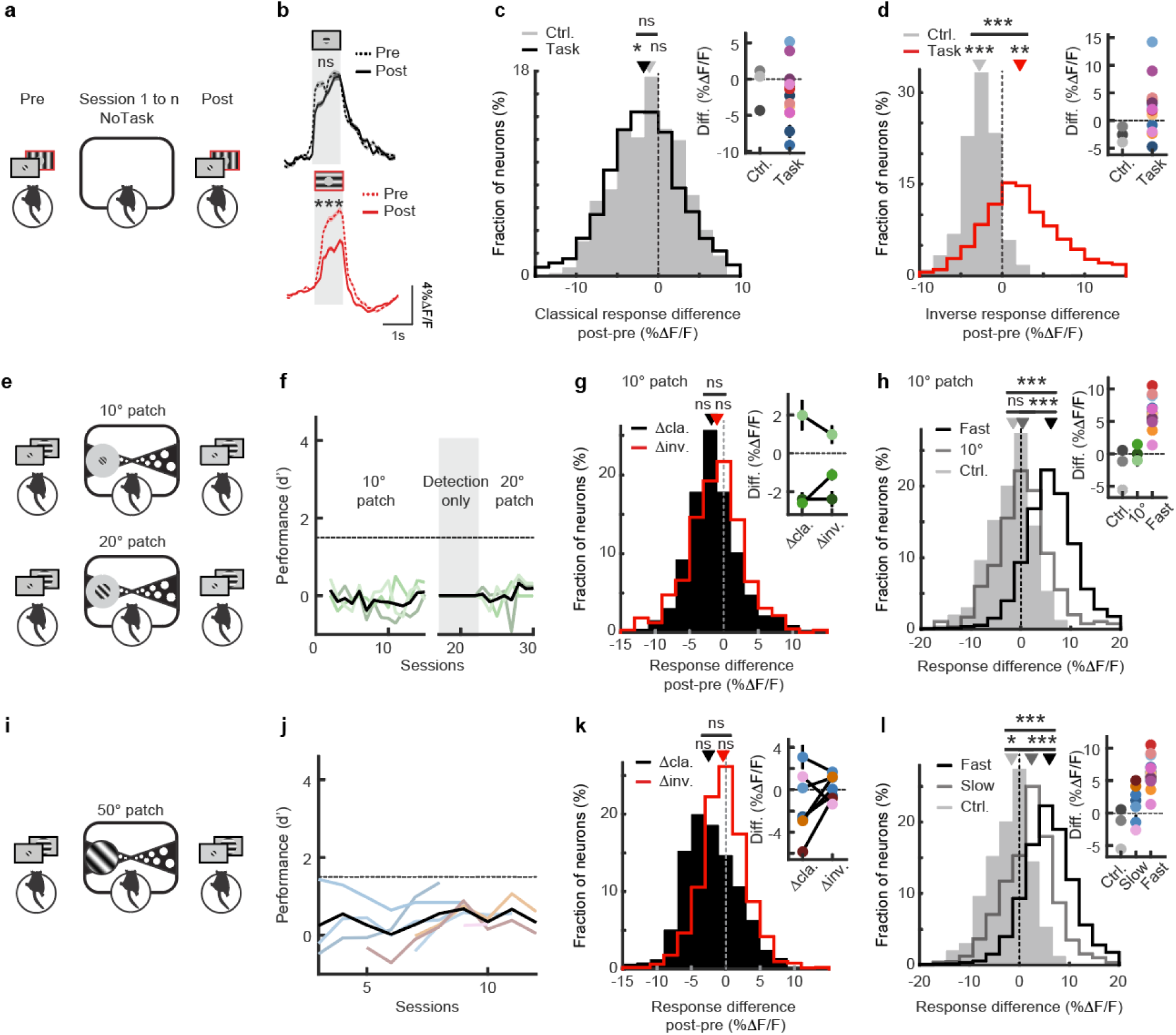
The shift towards feedback-driven responses depends on successful learning (related to Figure 1**). a**, Experimental paradigm of the control cohort. Visual response properties were measured before and after sessions without the task (grey screen, random rewards). **b**, Population-averaged responses of V1 neurons of control mice to a 20° classical (top) and a 20° inverse (bottom) stimulus of the rewarded orientation before (dotted line) and after (solid line) the control sessions (394 neurons in 3 mice). **c**, Difference between post- and pre-exposure responses to the classical stimulus for control mice (Ctrl., grey) and for mice that learned the task (Task, black; 4,042 neurons in 14 mice). Triangles, medians; vertical dotted line, 0. Inset, population-averaged differences for each mouse. Hierarchical bootstrap. **d**, Same as **c**, for the inverse stimulus. **e**, Experimental paradigm of the small-patch cohort, trained with a 10° (top) and subsequently with a 20° (bottom) grating patch. **f**, Task performance across sessions for individual mice (green lines) and their average (black line; 3 mice). Mice were first trained with the 10° patch and then with the 20° patch, including sessions of a detection task (rewarded grating only; grey shading). Dashed line, performance criterion (dʹ = 1.5). **g**, Difference between post- and pre-training responses to a 20° classical stimulus of the orthogonal orientation (Δcla., black) and to a 20° inverse stimulus of the rewarded orientation (Δinv., red) for the small-patch cohort after training with the 10° patch (650 neurons in 3 mice). Same conventions as in **c**. **h**, Δinverse − Δclassical (as in **g**) for mice that learned the task (Fast, black), the small-patch cohort (10°, dark grey) and the control cohort (Ctrl., light grey). Same conventions as in **c**. **i**, Experimental paradigm of mice trained with the 50° grating that did not reach the performance criterion (slow learners). **j**, Task performance of slow learners across sessions (coloured lines) and their average (black line; 7 mice). **k**, Same as **g**, for slow learners (1,457 neurons in 7 mice). **l**, Same as **h**, for mice that learned the task (Fast), slow learners (Slow) and the control cohort (Ctrl.).

**Supplementary Figure 3.**
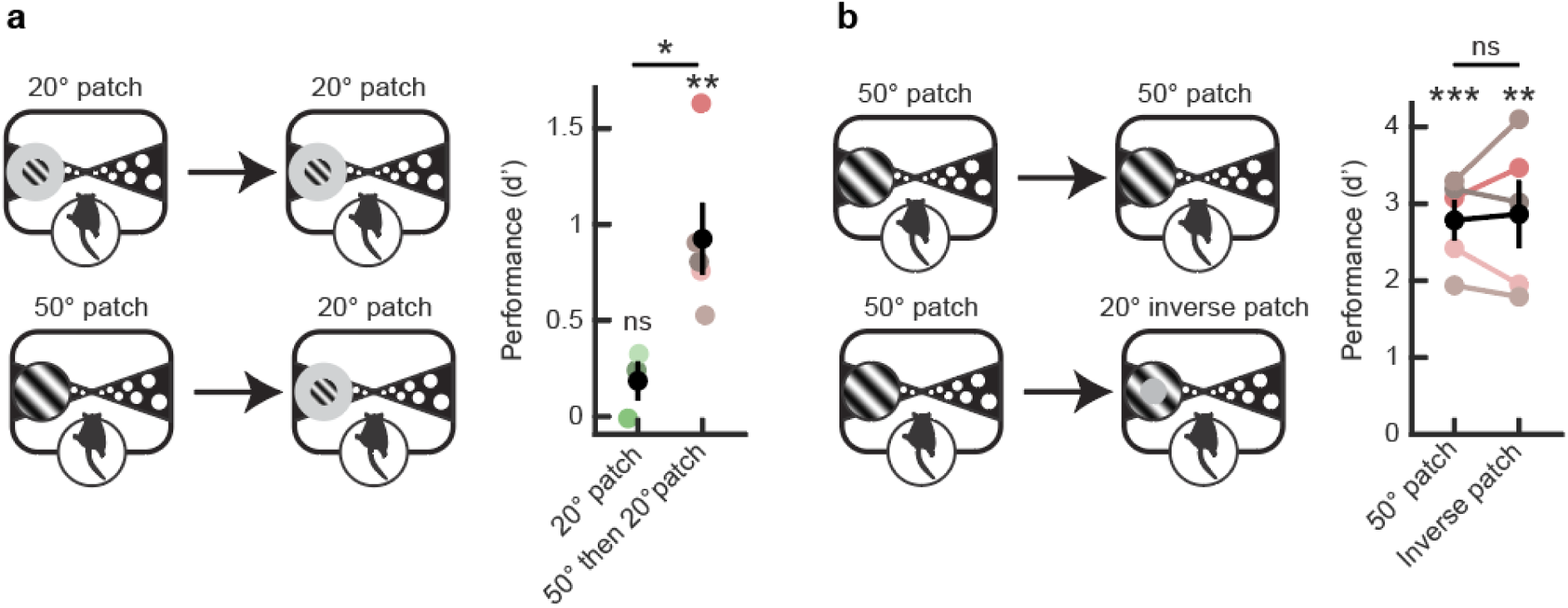
Mice trained with a large grating perform the task with a smaller grating and with an inverse grating (related to Figure 1**). a**, Left, mice trained and tested with a 20° grating patch (top; small-patch cohort) and mice trained with the 50° grating and tested with a 20° grating patch (bottom). Right, performance (dʹ) in the last session with the 20° patch (3 and 5 mice). Coloured dots, individual mice; black, mean ± s.e.m. Two-sided unpaired t-test between groups (horizontal bar) and one-sample t-tests against 0. **b**, Left, mice trained with the 50° grating and tested with the 50° grating (top) or with a 20° inverse grating (bottom). Right, performance in the last session before testing and in **the test session for** the inverse grating (5 mice). Two-sided paired t-test between conditions (horizontal bar) and one-sample t-tests against 0.

**Supplementary Figure 4.**
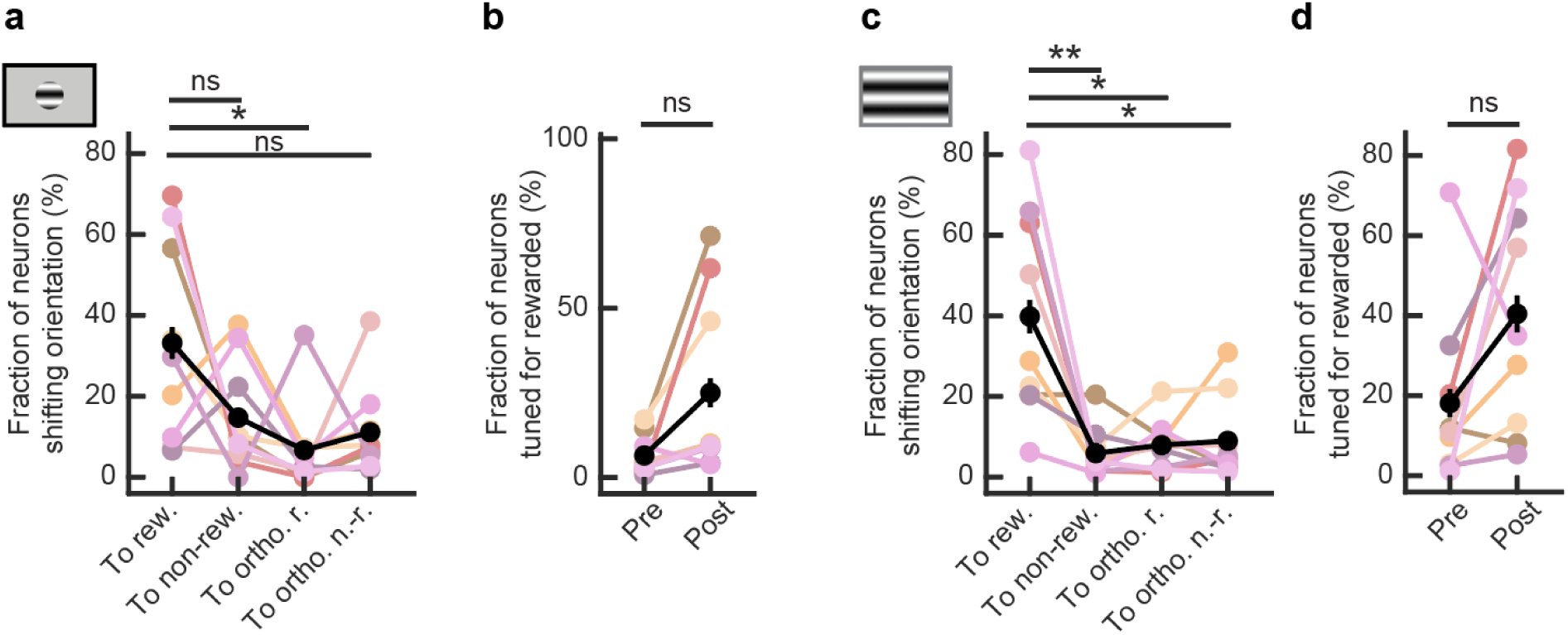
Task-specific visual properties are specifically enhanced in feedback circuits (related to Figure 2). **a**, Fraction of orientation-tuned neurons that shifted the preferred orientation of their classical (feedforward) receptive field towards each orientation after learning (9 mice). Coloured dots, individual mice; black dots, mean across mice. Two-sided paired t-test against the rewarded orientation. **b**, Fraction of neurons with a classical receptive field tuned to the rewarded orientation before and after learning. Same conventions as in **a**. **c**,**d**, Same as **a**,**b**, for full-field gratings.

**Supplementary Figure 5.**
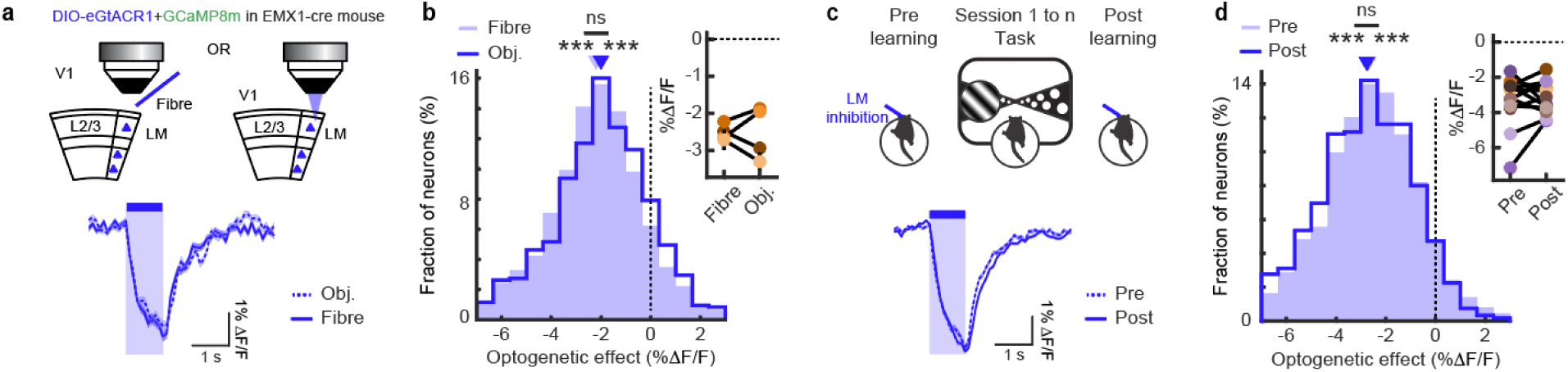
Strong and stable inhibition of higher visual area LM neurons with an inhibitory opsin (related to Figure 2). **a**, Top, conditional expression of eGtACR1 and GCaMP8m in excitatory neurons of LM (EMX1-Cre mice). Light was delivered either through an optical fibre placed above LM (left) or through the objective (right). Bottom, population-averaged calcium activity of LM neurons aligned to light onset (blue bar and shading) with light delivered through the fibre (solid line) or the objective (dotted line). **b**, Effect of silencing on LM neurons with light delivered through the fibre or the objective, before learning (949 neurons in 4 mice). Triangles, medians; vertical dotted line, 0. Inset, population-averaged effects for each mouse. Hierarchical bootstrap. **c**, Top, experimental paradigm: LM was silenced through the fibre before and after learning. Bottom, population-averaged calcium activity of LM neurons aligned to light onset before (dotted line) and after (solid line) learning. **d**, Effect of silencing on LM neurons before (light blue) and after (blue) learning (949 neurons before and 858 neurons after learning in 4 mice). Same conventions as in **b**.

**Supplementary Figure 6.**
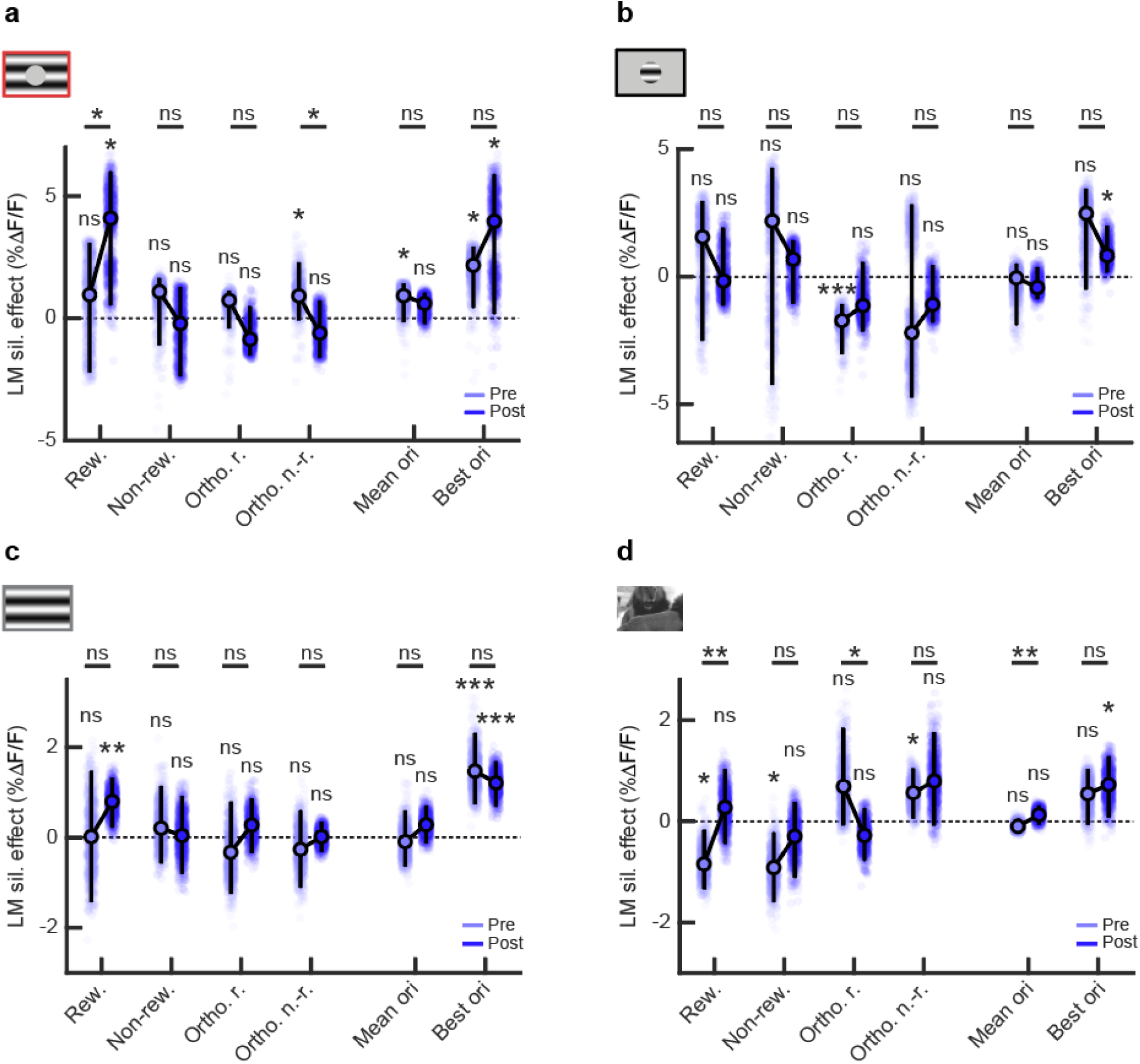
Learning-induced change in LM dependence for each stimulus and orientation (related to Figure 2**). a**, Effect of LM silencing (control − silencing) on responses to the 20° inverse stimulus at each orientation, averaged across orientations (Mean ori) and at the preferred orientation of each neuron in each session (Best ori), before (light blue) and after (blue) learning (252 neurons in 7 mice). Dots, 1,000 hierarchical bootstrap samples of the population mean; circles and error bars, mean and 95% confidence interval. Stars next to the data, effect versus 0; stars above horizontal bars, before versus after learning. Hierarchical bootstrap. **b**, Same as **a**, for the 20° classical stimulus (176 neurons responsive to the classical stimulus before and after learning, 7 mice). **c**, Same as **a**, for full-field gratings (2,870 neurons with a positive full-field response before and after learning, 7 mice). **d**, Same as **a**, for natural-movie epochs with high content of each orientation in the feedback receptive field (1,725 neurons in 7 mice).

**Supplementary Figure 7.**
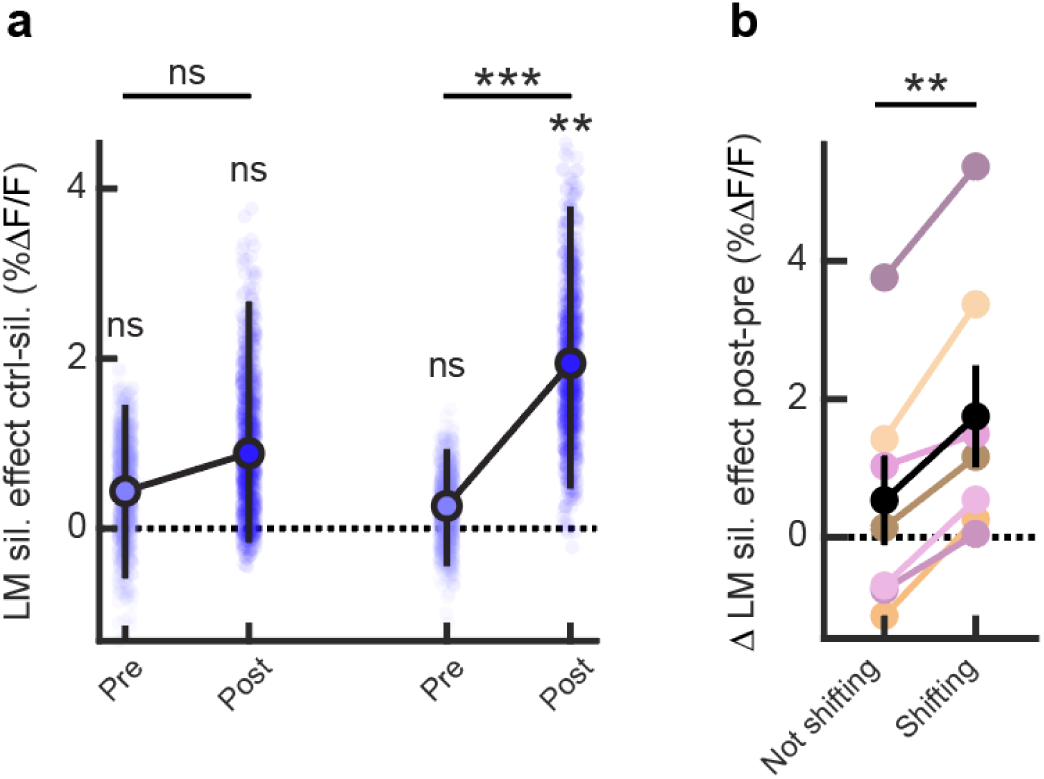
The increase in LM dependence is carried by neurons that retune towards the rewarded orientation (related to Figure 2**). a**, Effect of LM silencing (control − silencing) on responses to the 20° inverse stimulus at the preferred orientation, before and after learning, for neurons that did not shift (left) or shifted (right) their preferred orientation towards the rewarded orientation (7 mice). Group assignment and effect were estimated on separate trials (see **Methods**). Dots, 1,000 hierarchical bootstrap samples of the population mean; circles and error bars, mean and 95% confidence interval. Hierarchical bootstrap. **b**, Learning-induced change (post − pre) in the effect of LM silencing for non-shifting and shifting neurons of each mouse. Coloured dots, individual mice; black, mean ± s.e.m. Two-sided paired t-test.

**Supplementary Figure 8.**
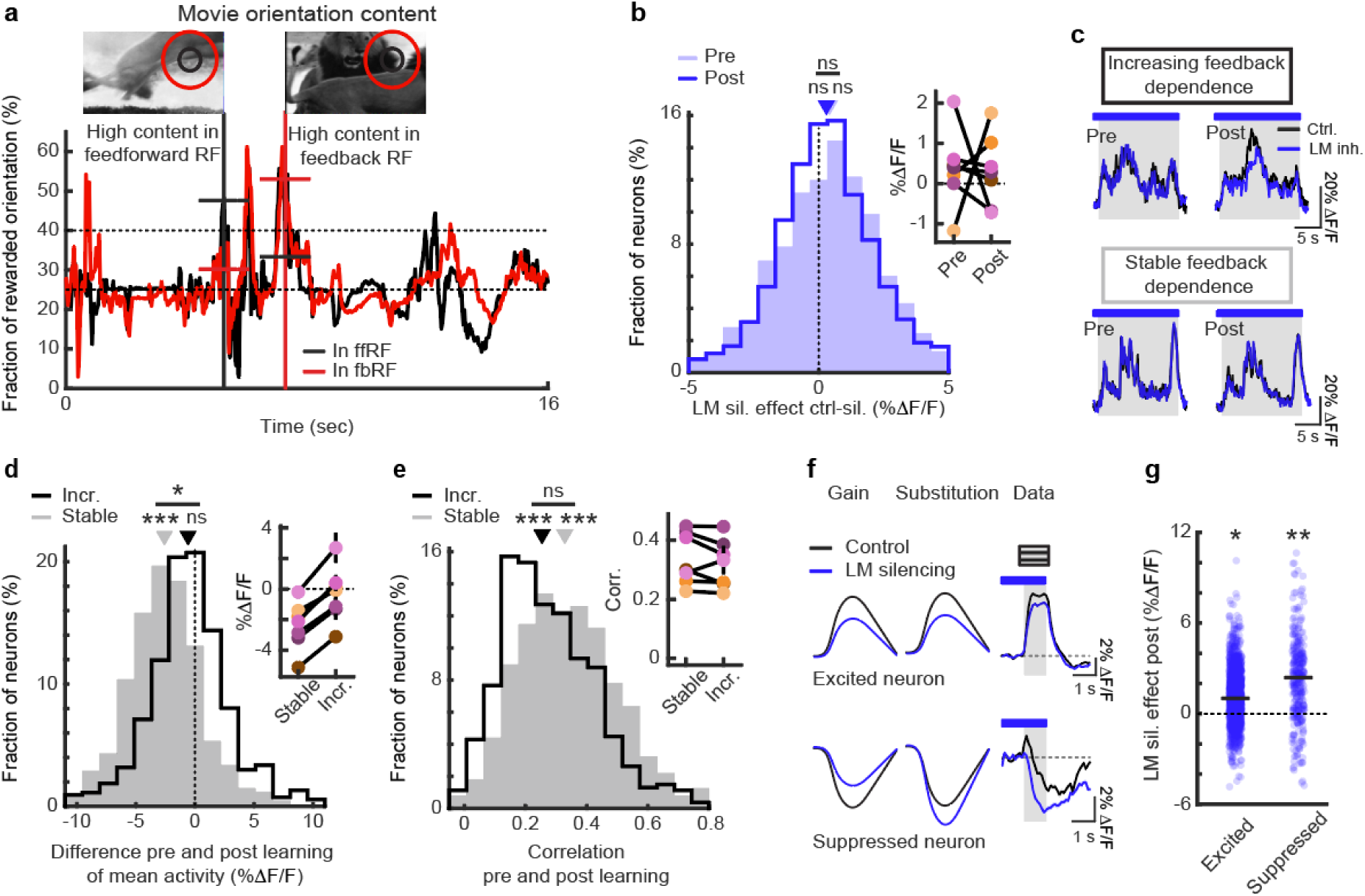
Feedback dependence of natural-movie responses and additive contribution of LM (related to Figure 2**). a**, Rewarded-orientation content of the natural movie in the feedforward (black) and the feedback (red) receptive field of an example neuron. Dashed lines, 25% (equal content of the four orientations) and 40% (threshold for high content). Top, example frames with high rewarded-orientation content in the feedforward (left) or the feedback (right) receptive field. **b**, Effect of LM silencing (control − silencing) on natural-movie responses before (light blue) and after (blue) learning (1,725 neurons in 7 mice). Triangles, medians; vertical dotted line, 0. Inset, population-averaged effects for each mouse. Hierarchical bootstrap. **c**, Responses of example neurons with an increasing (top) or stable (bottom) feedback dependence to the natural movie with (blue) and without (black) LM silencing, before and after learning. Blue bar, light on. **d**, Learning-induced change (post − pre) in the mean natural-movie response of neurons with an increasing (Incr., black; 439 neurons) or a stable (grey; 886 neurons) feedback dependence (7 mice). Same conventions as in **b**. **e**, Correlation between the pre- and post-learning responses to the natural movie (same neurons as in **d**). Same conventions as in **b**. **f**, Left, predictions of a gain (multiplicative) and a substitution (additive) model for the effect of LM silencing on a neuron excited (top) or suppressed (bottom) by a full-field grating. Right, population-averaged responses of excited and suppressed neurons to the rewarded full-field grating with (blue) and without (black) LM silencing after learning. **g**, Effect of LM silencing (control − silencing) after learning for excited (1,629 neurons) and suppressed (324 neurons) neurons (7 mice). Dots, individual neurons; horizontal lines, means. Hierarchical bootstrap.

**Supplementary Figure 9.**
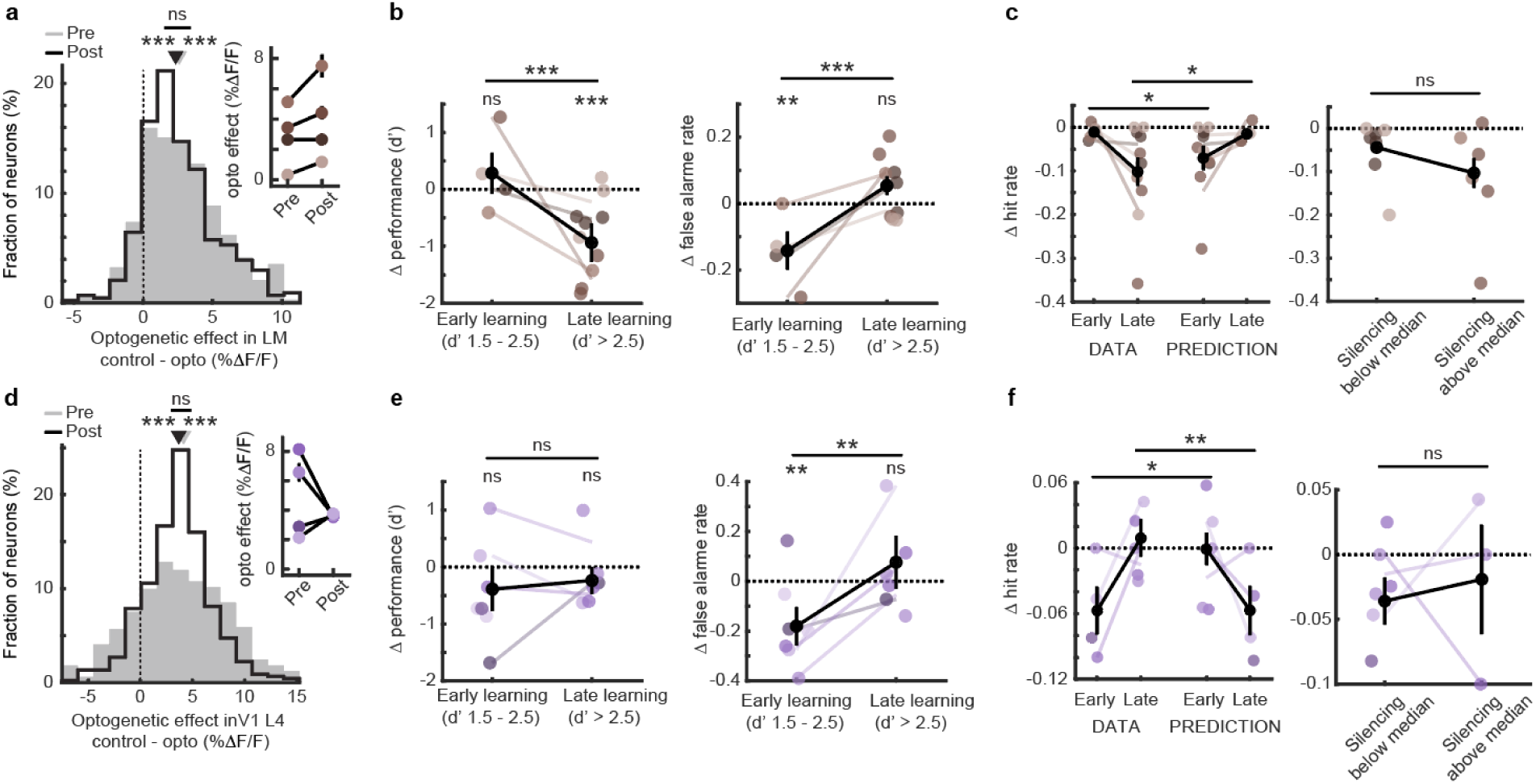
Silencing strength and additional behavioural measures (related to Figure 4**). a**, Effect of silencing (control − silencing) on the responses of LM neurons to 50° patch gratings before (grey) and after (black) learning (339 and 435 neurons in 4 mice). Triangles, medians; vertical dotted line, 0. Inset, population-averaged effect for each mouse. Hierarchical bootstrap. **b**, Change in performance (dʹ, left) and in false-alarm rate (right) upon LM silencing early and late in learning (4 mice). Same conventions as in Figure 4c. Hierarchical bootstrap (mice, then session groups). **c**, Left, observed change in hit rate upon LM silencing (Data) and change predicted from the change in silencing strength between before and after learning (Prediction; see **Methods**). Right, change in hit rate for session groups with a silencing strength below and above the median. Same conventions as in **b**. **d**–**f**, Same as **a**–**c**, for layer 4 silencing (**d**, 492 and 444 neurons in 4 mice; **e**, 6 mice; **f**, 4 mice imaged before and after learning).

**Supplementary Table 1.**
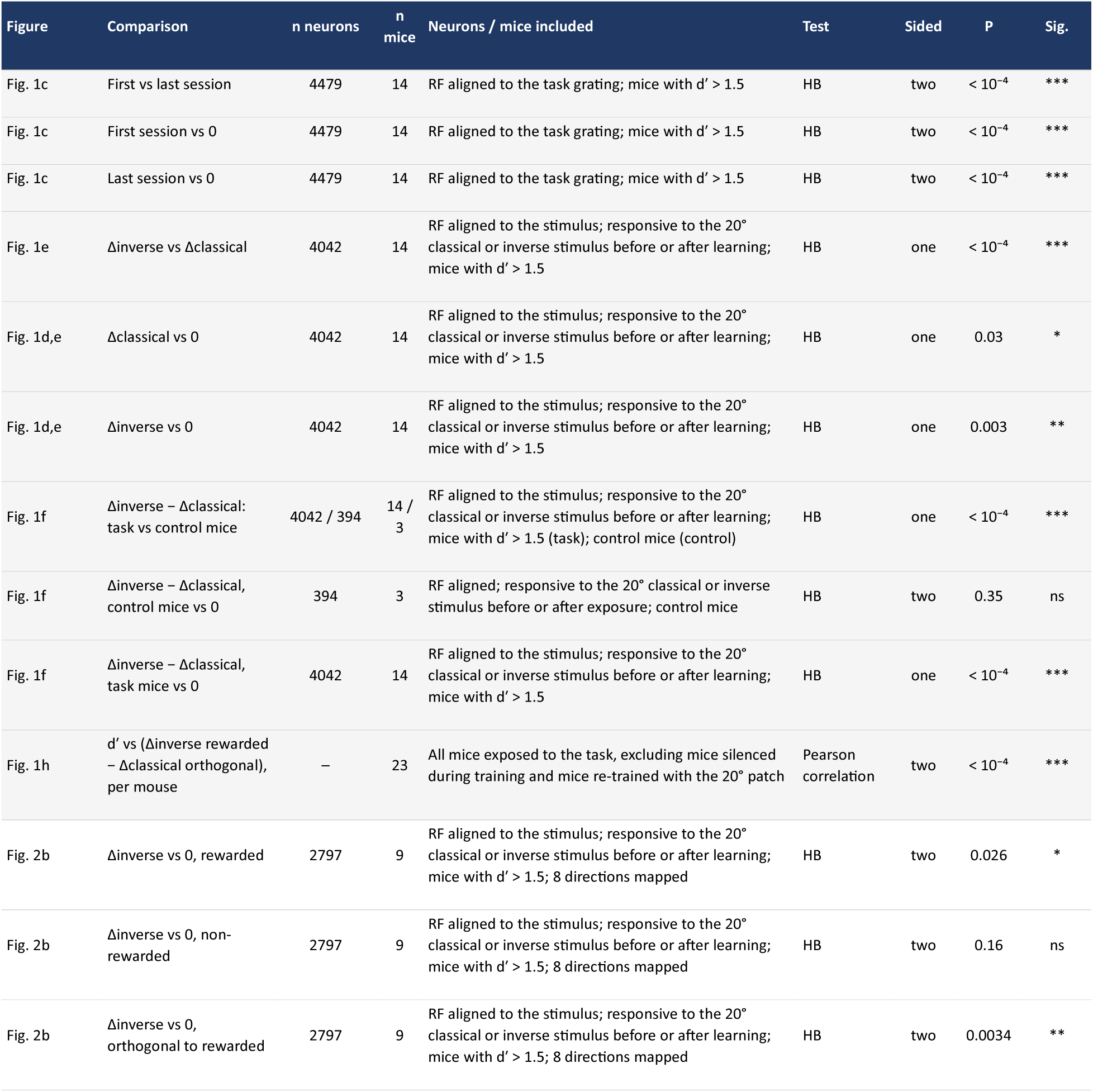
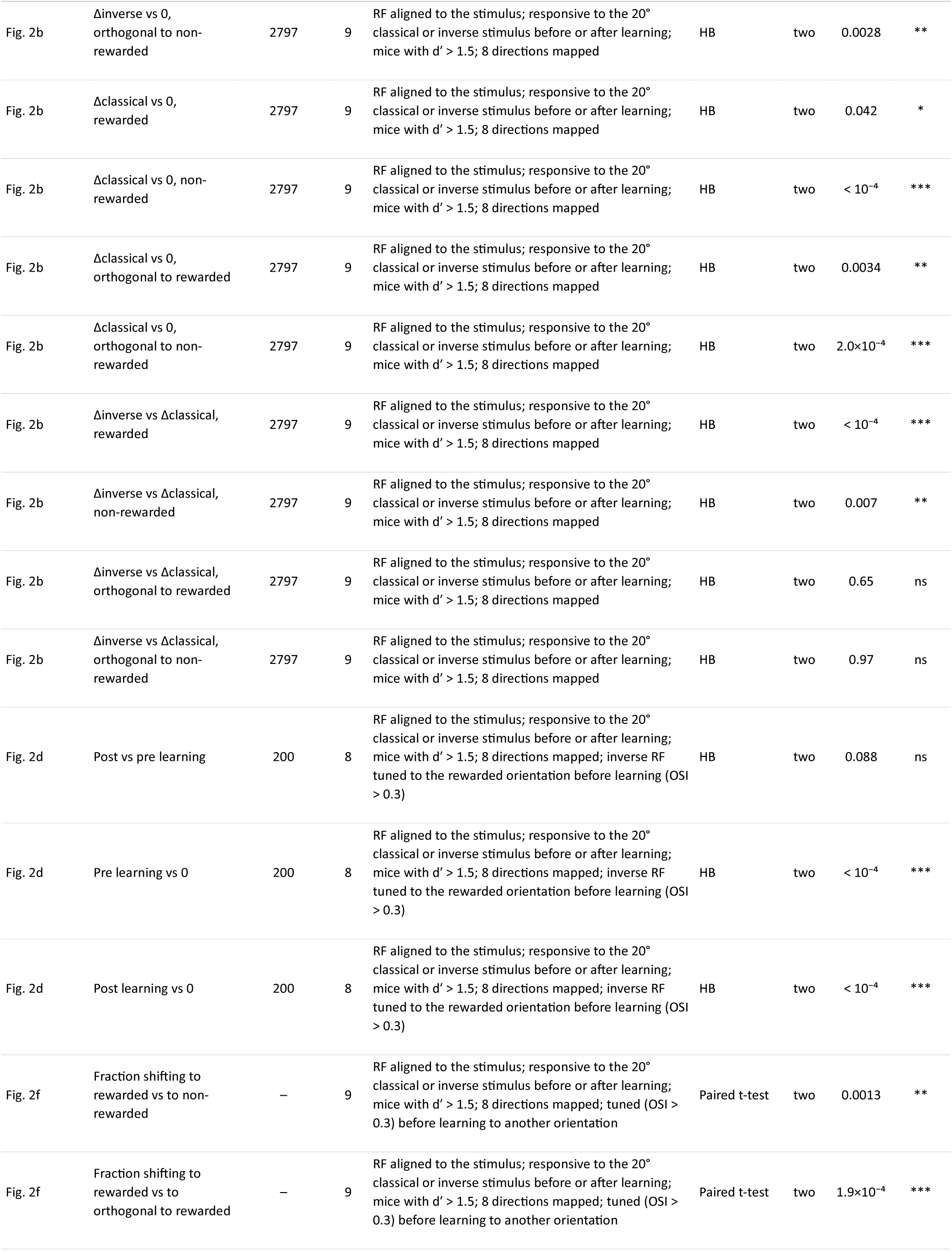
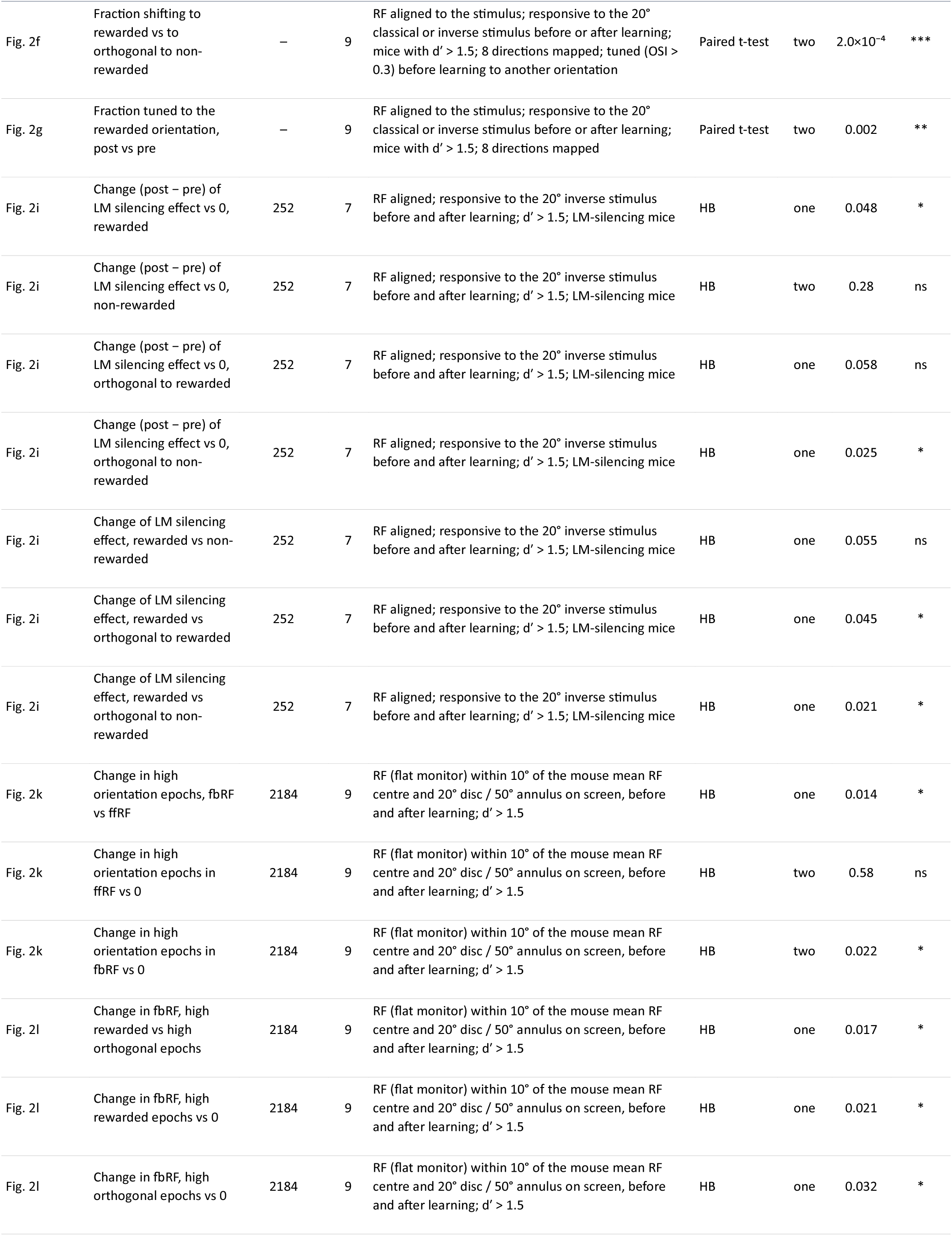
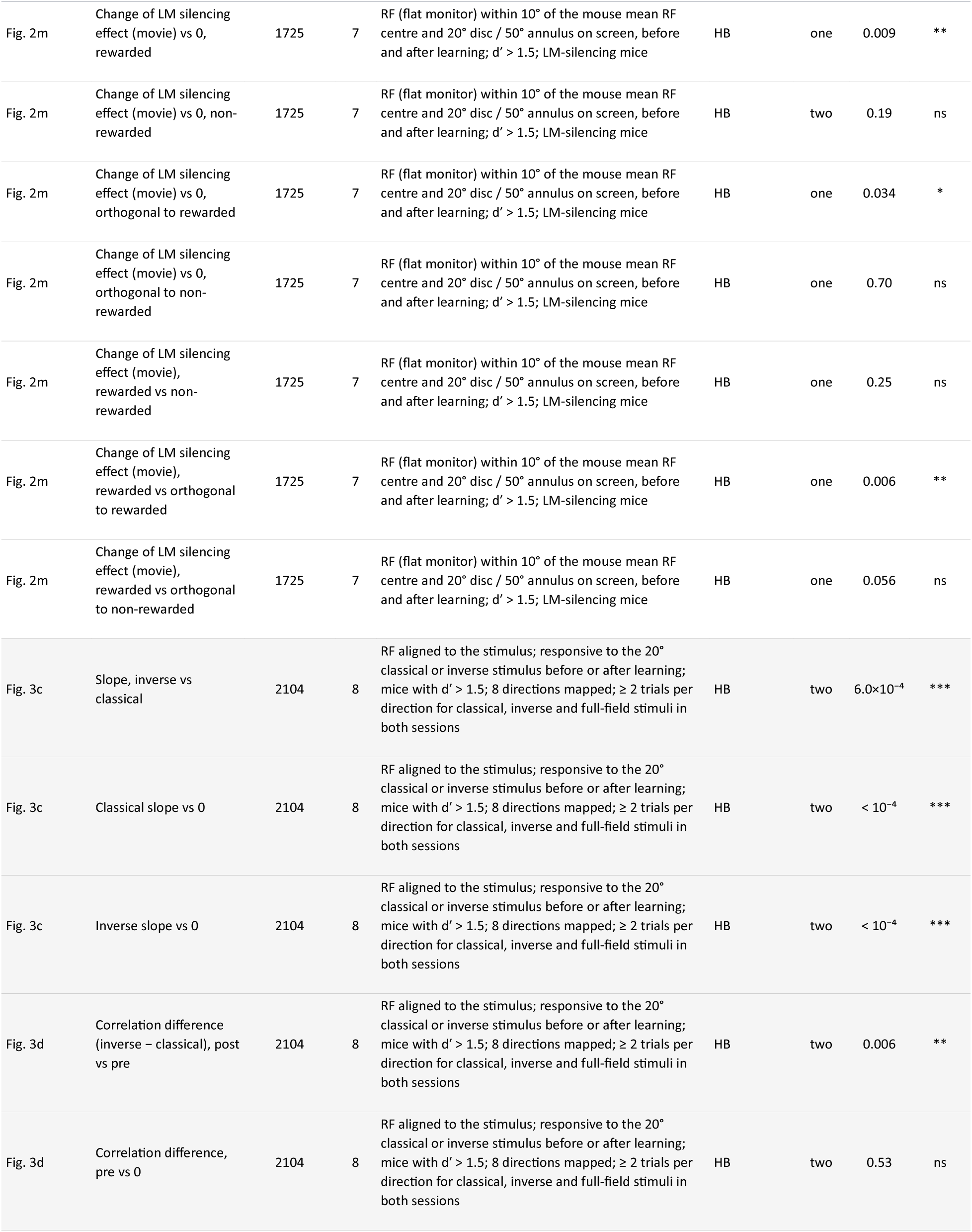
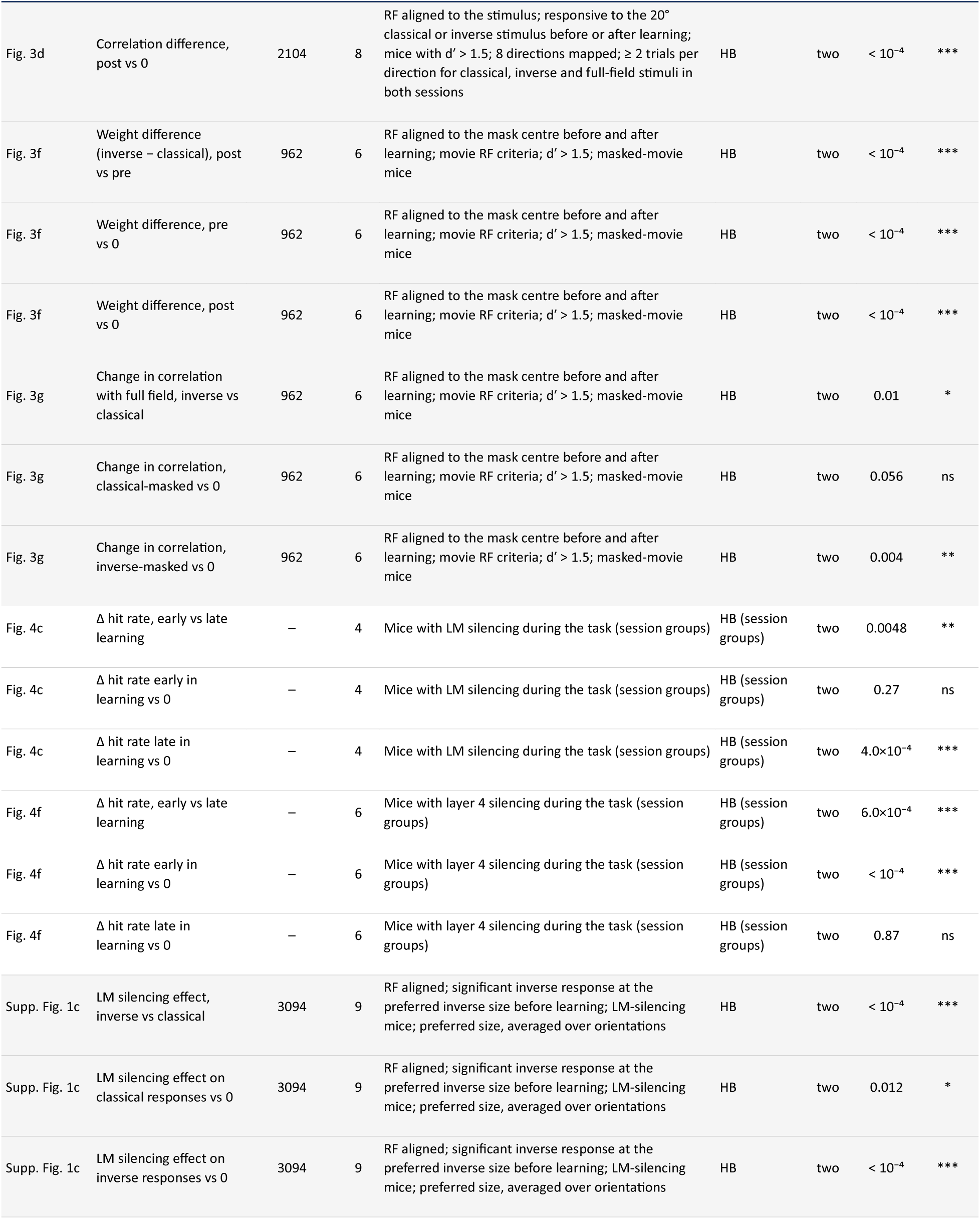
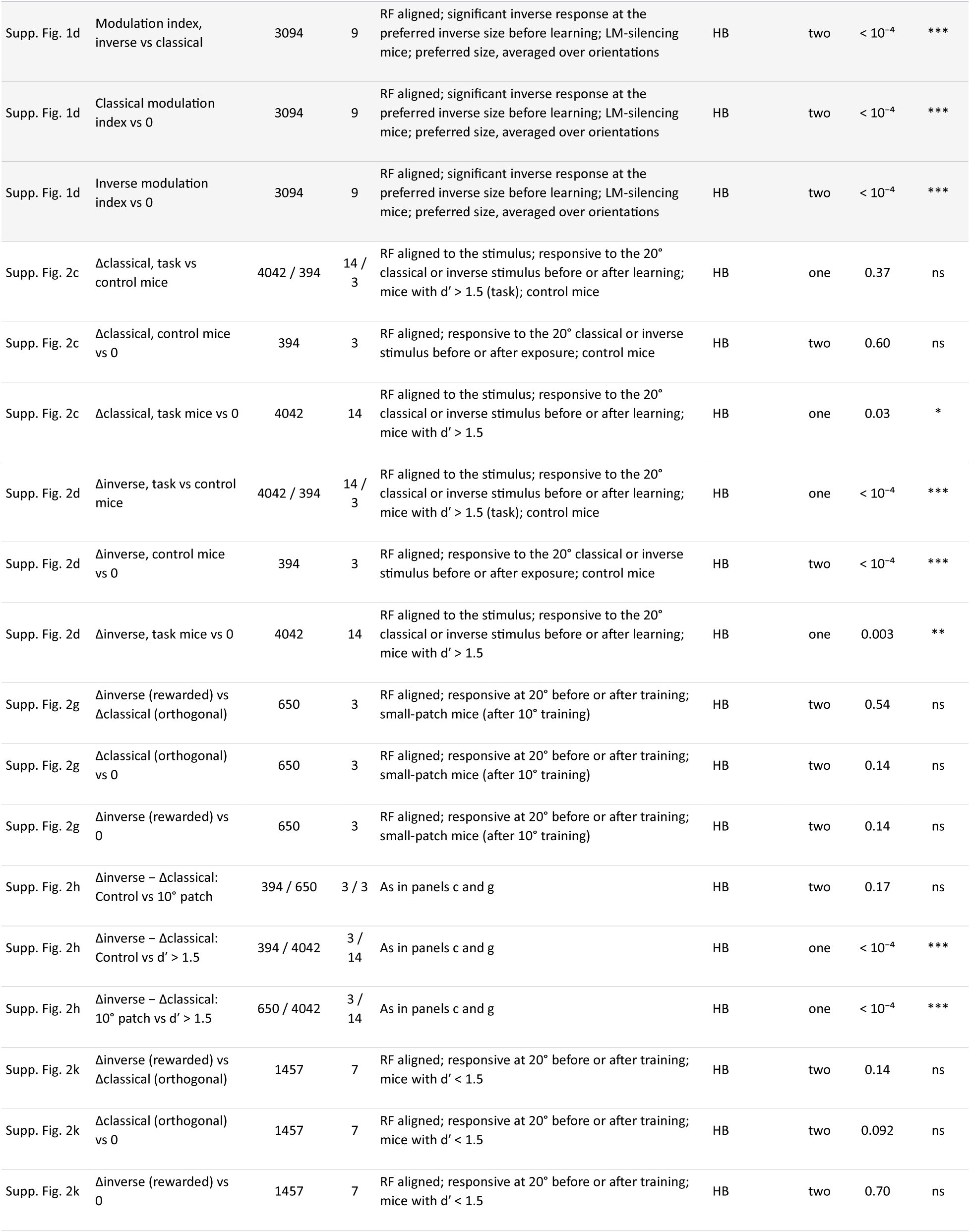
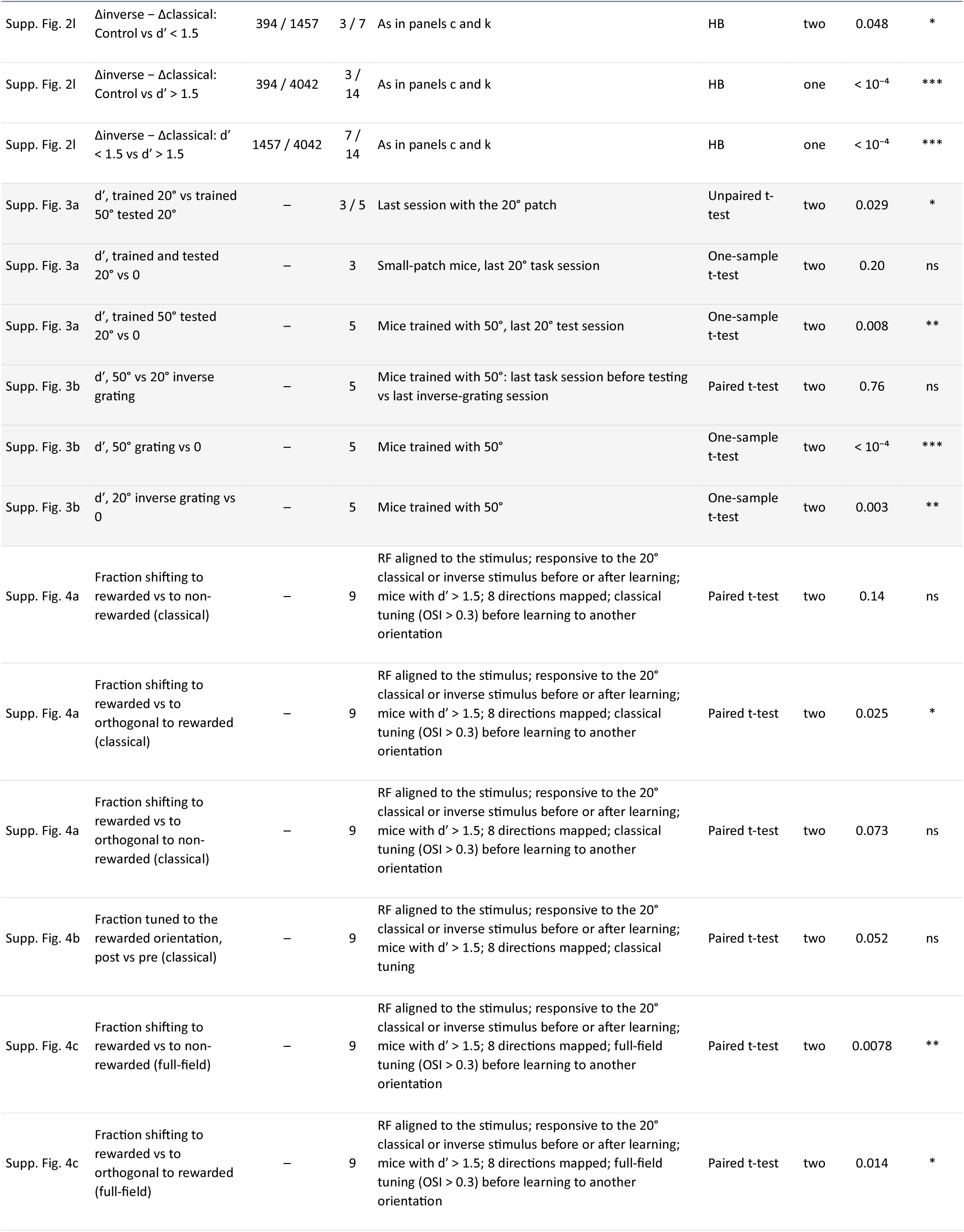
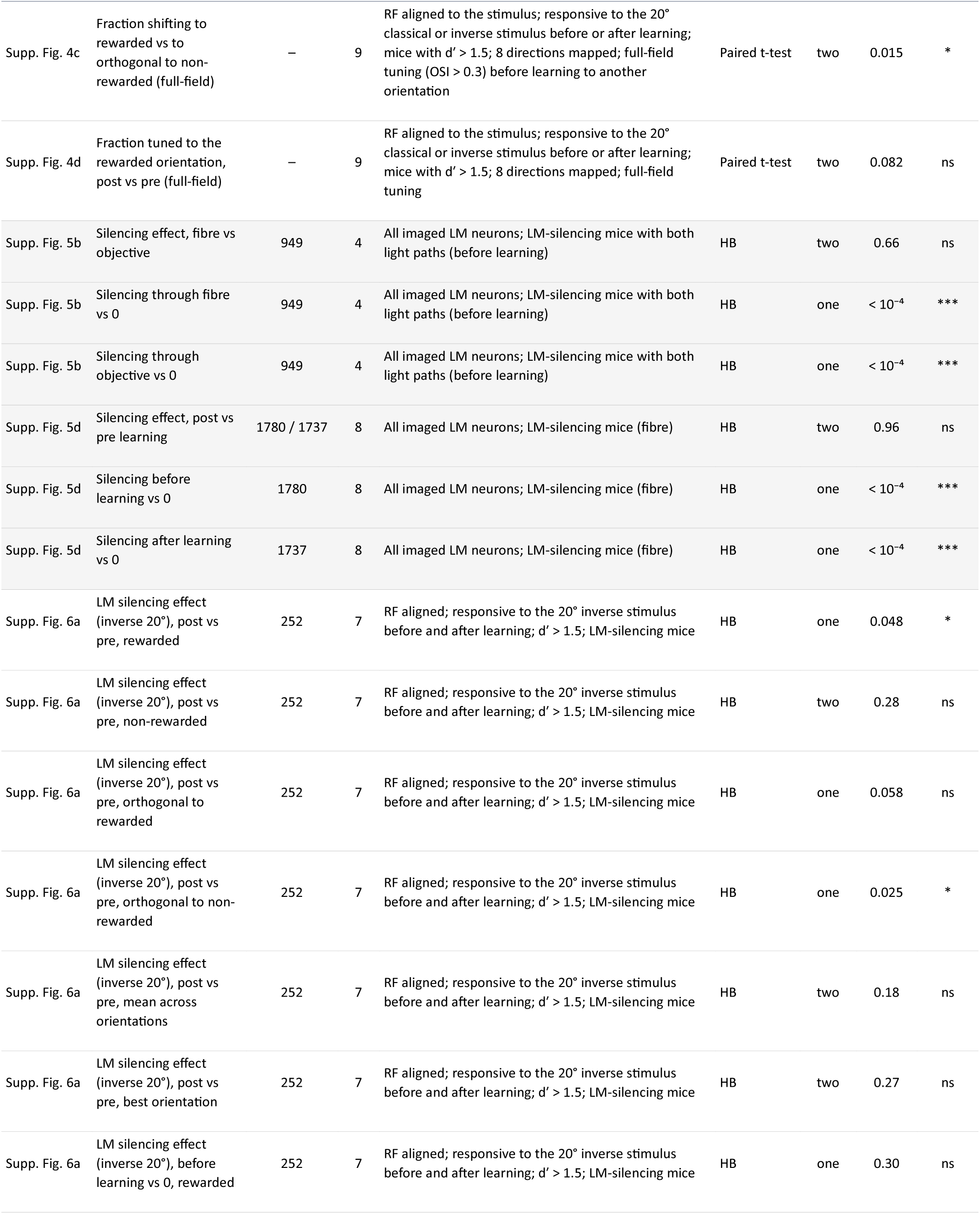
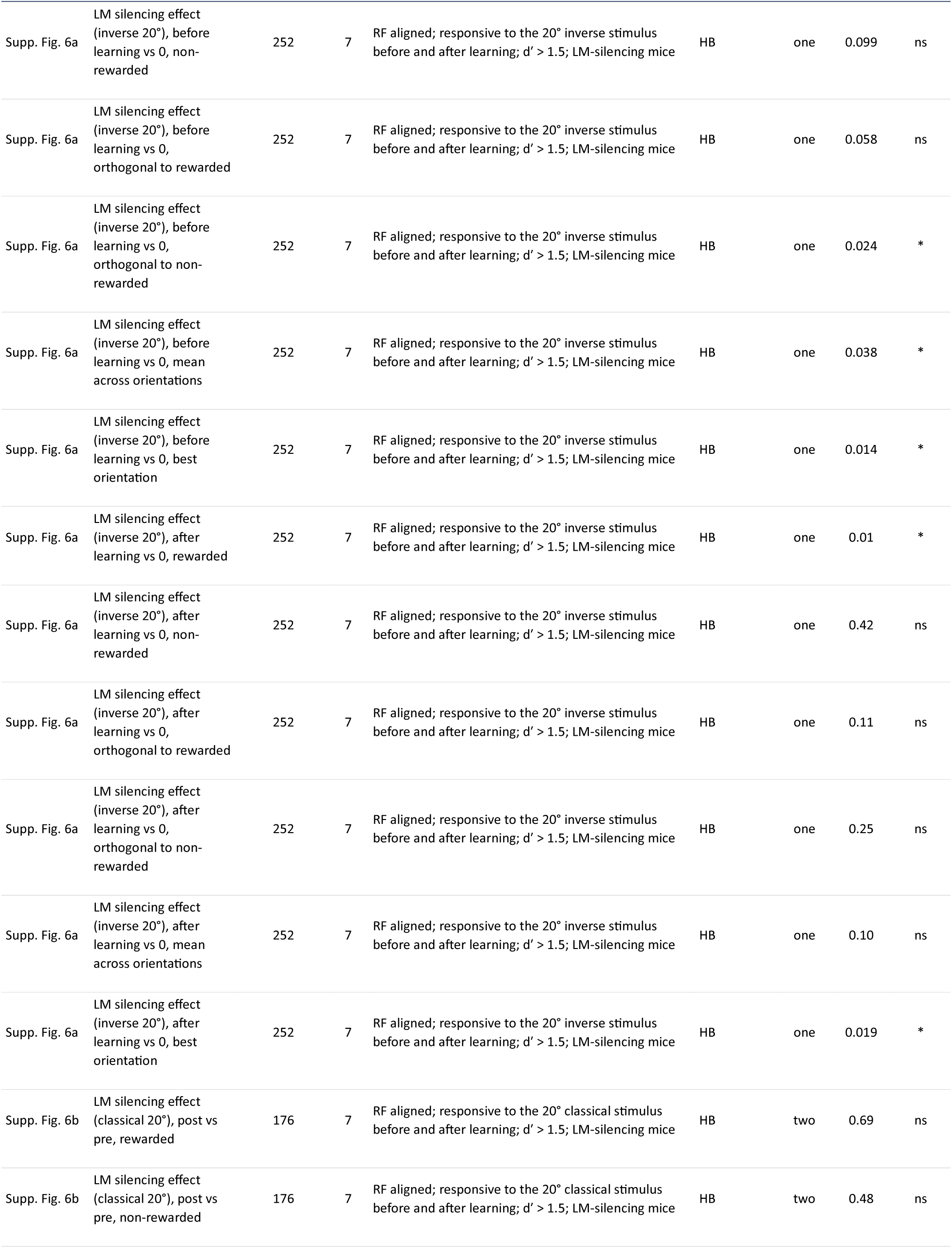
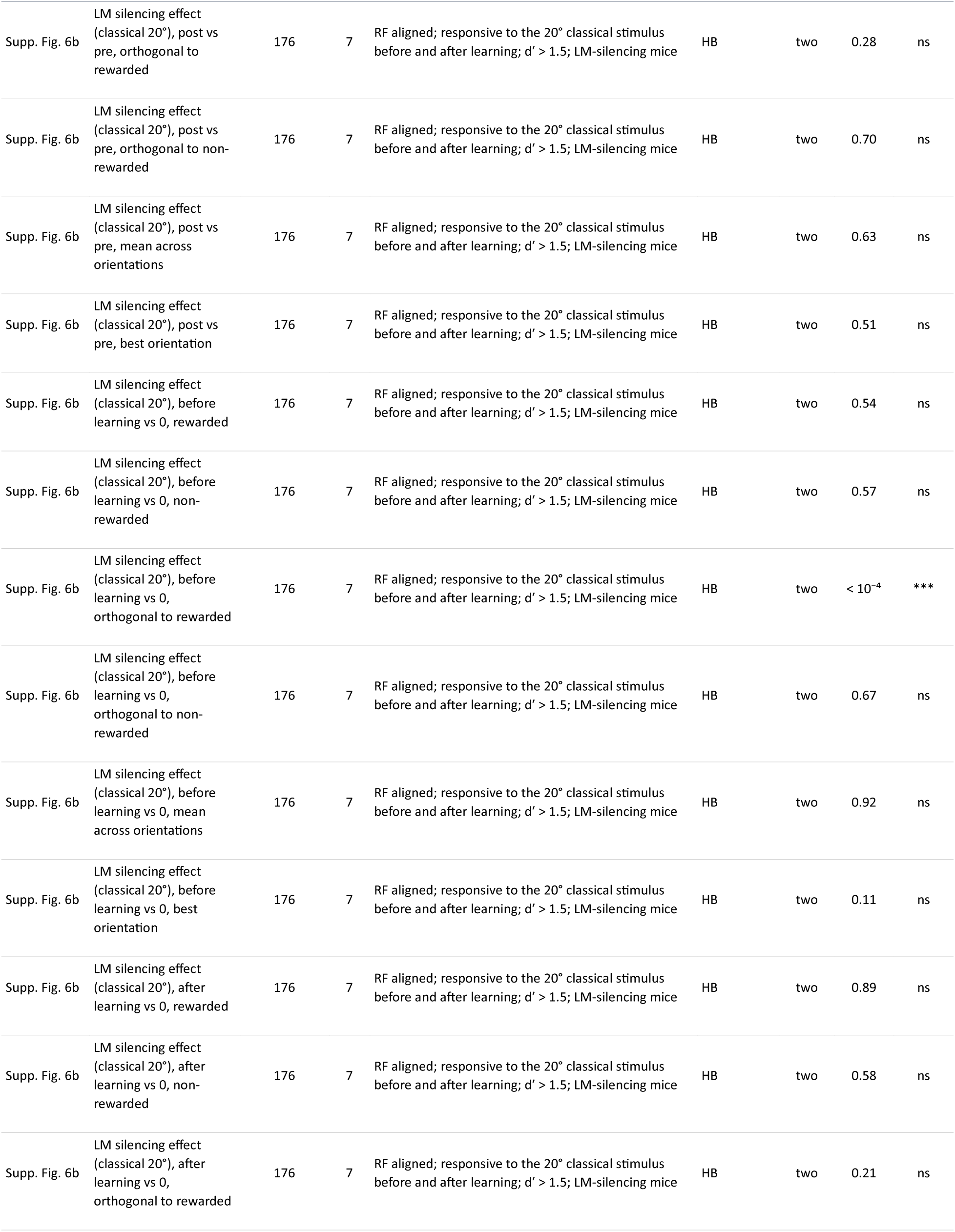
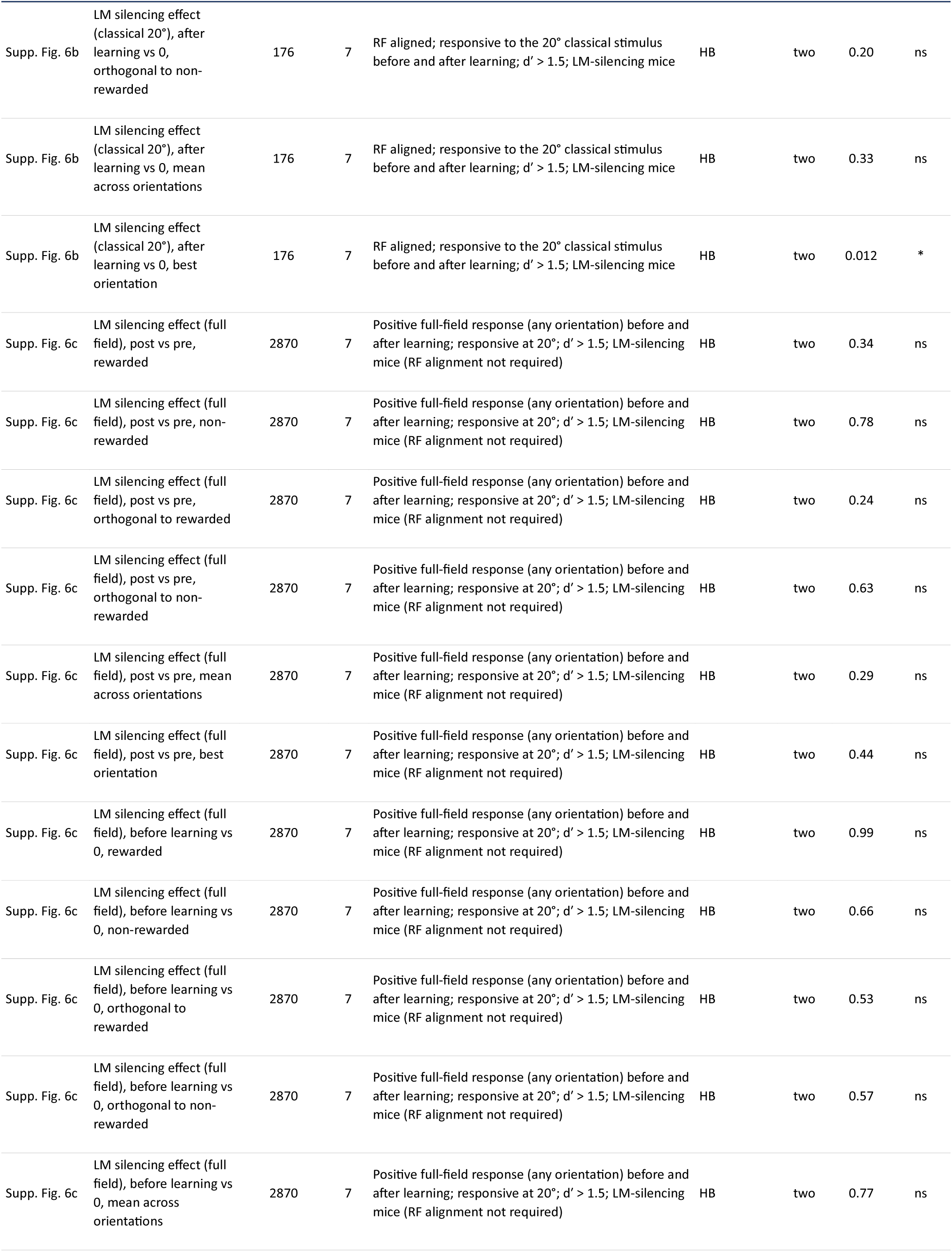
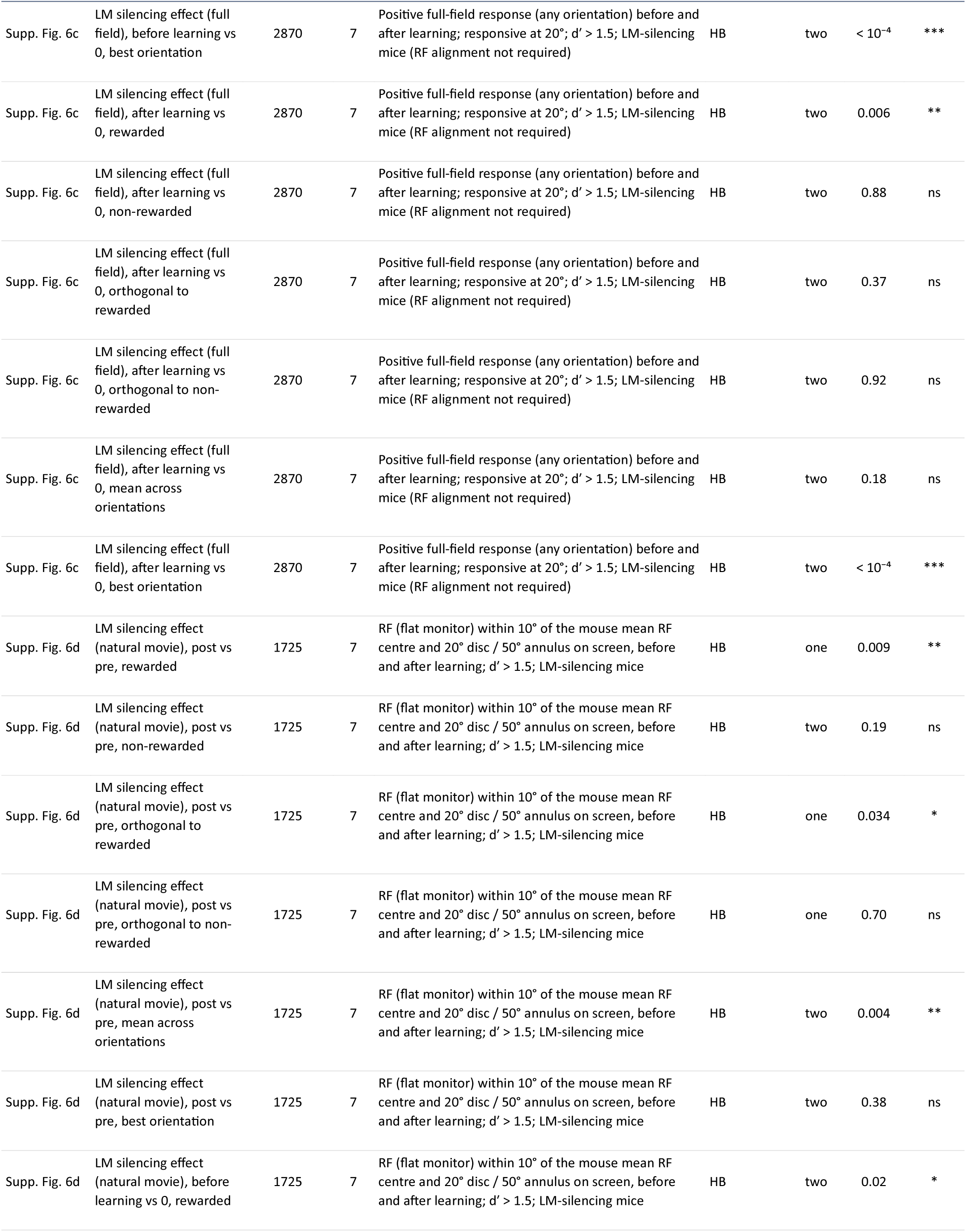
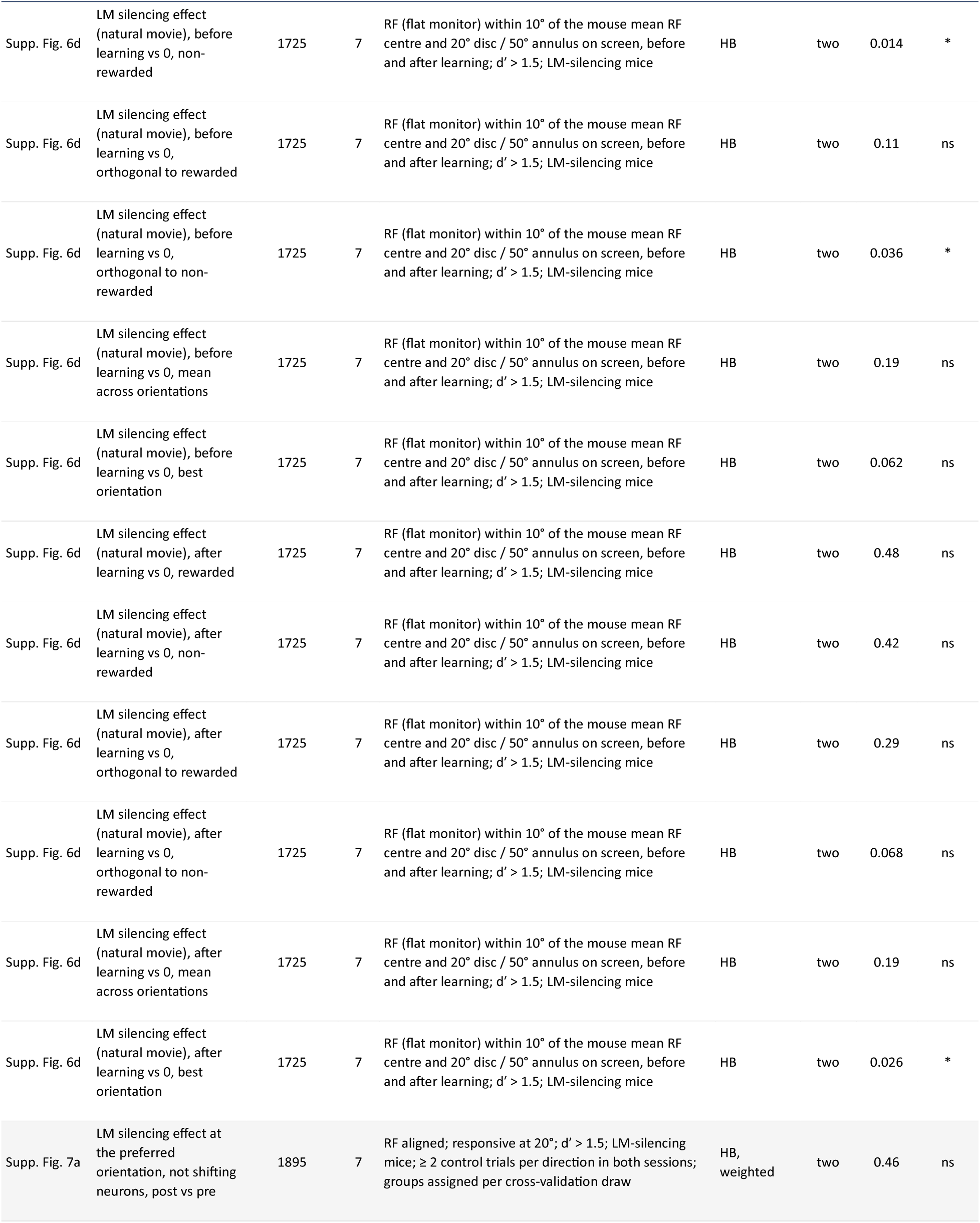
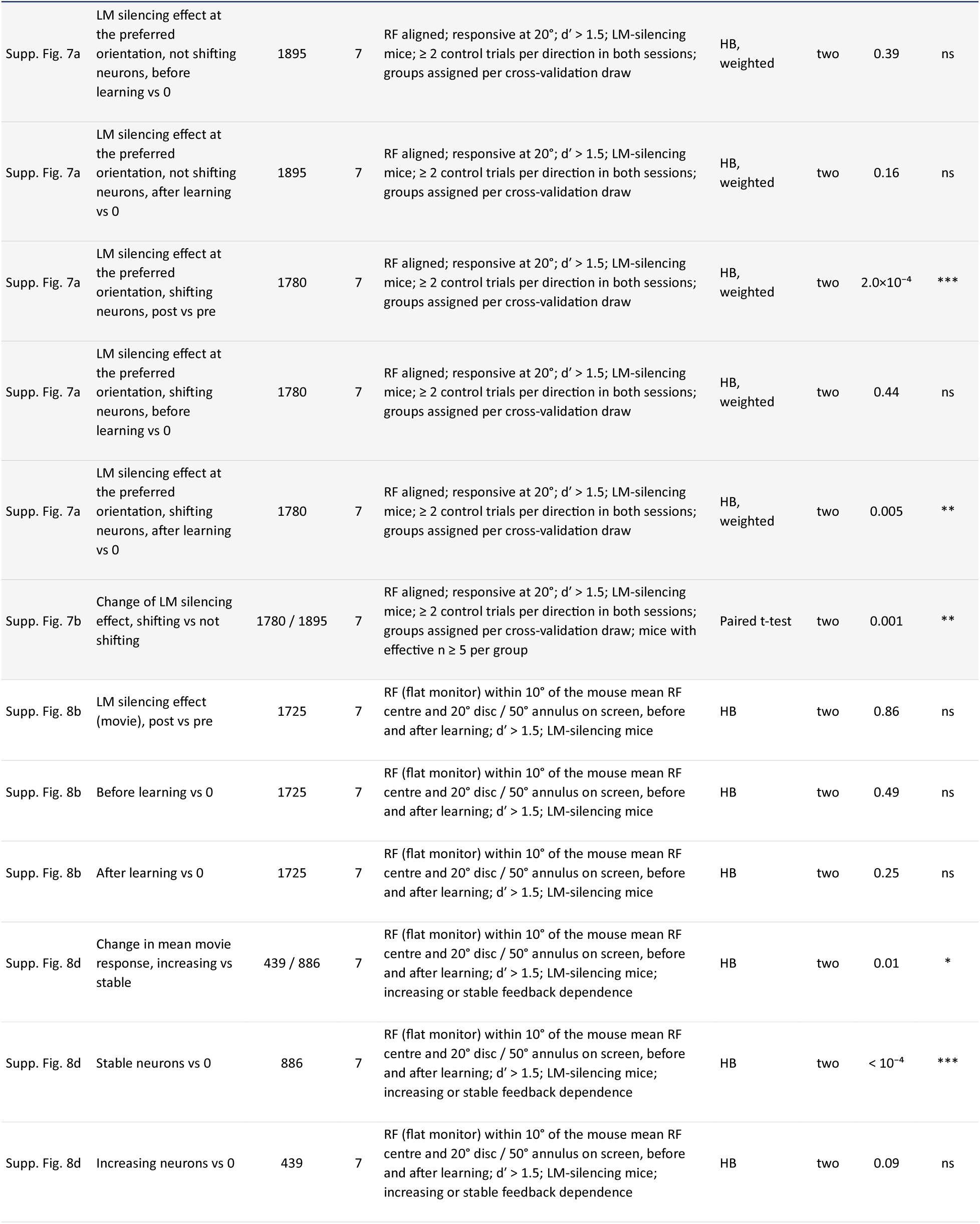
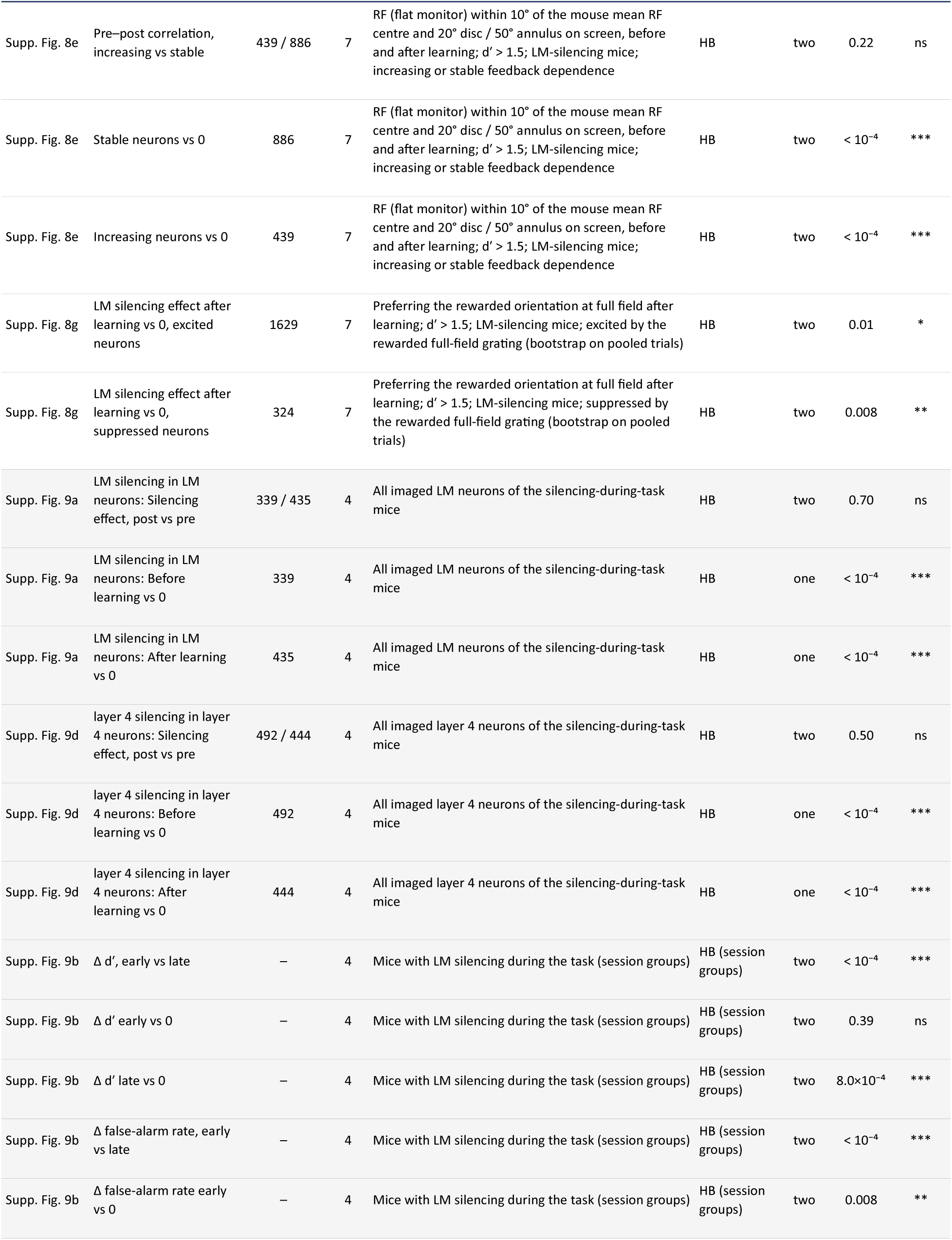
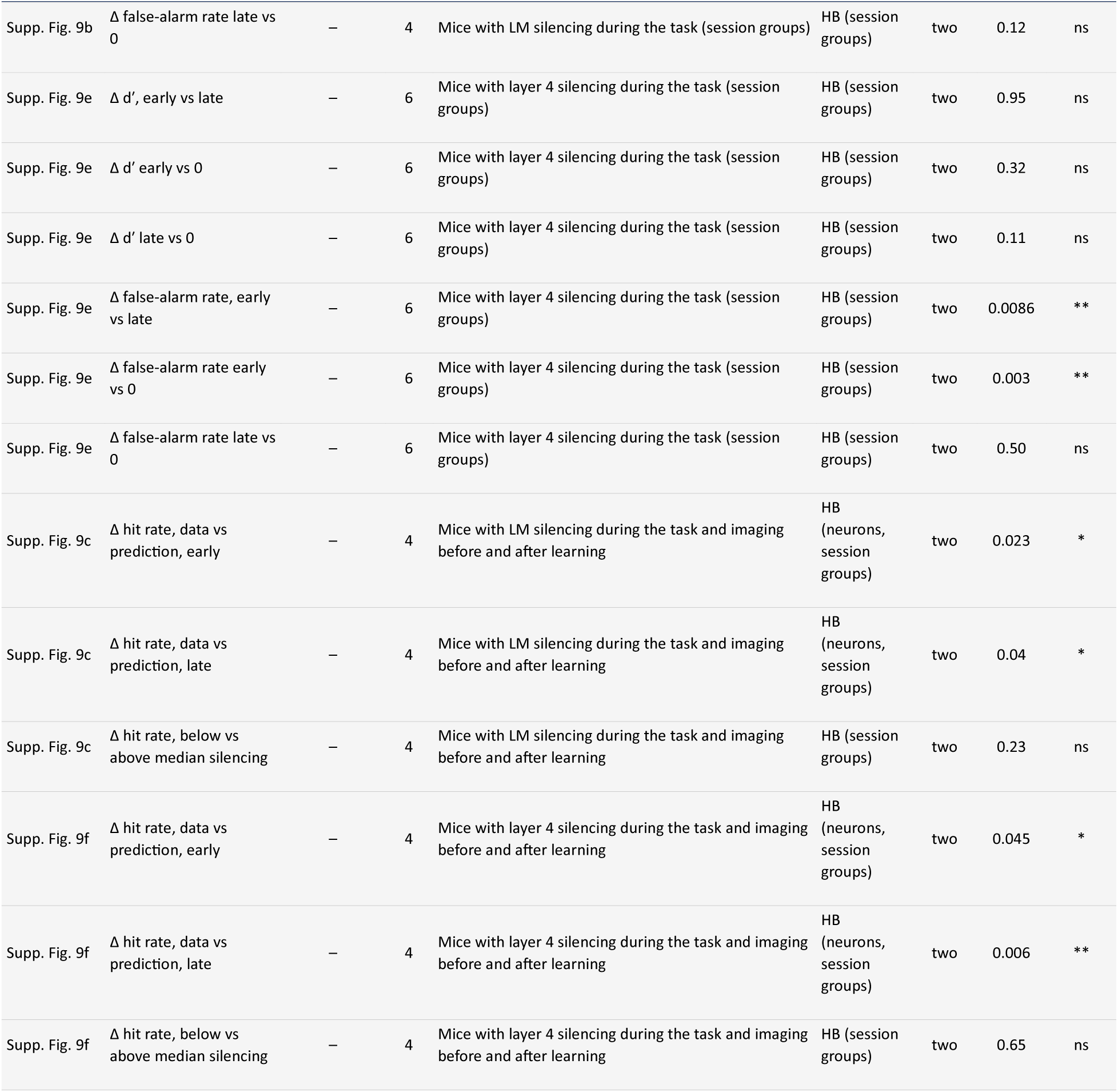
Statistical tests. HB, hierarchical bootstrap (resampling of mice, then of neurons; 10,000 resamples); HB (session groups), resampling of mice, then of behavioural session groups; HB, weighted, neurons weighted by the number of cross-validation draws (see Methods). One-sided bootstrap P values are computed in the direction of the observed mean, and used only where the direction was predicted (see Methods, Statistics); two-sided P values are twice the smaller tail. P values of 10⁻⁴ or less are reported as < 10⁻⁴ (resolution of 10,000 resamples). Sig.: ns, P ≥ 0.05; *P < 0.05; **P < 0.01; ***P < 0.001. Neuron inclusion criteria for each analysis are described in Methods. Sided, one- or two-sided test. fbRF and ffRF, feedback and feedforward receptive field.

## METHODS

### Animals

All experimental procedures were approved by the Veterinary Department of the Canton of Basel-Stadt, Switzerland. Mice of both sexes were maintained on a C57BL/6 background. We used 7 Scnn1a-Cre (IOB mouse facility), 2 Gad-mCherry (IOB mouse facility), 5 Gad-cre and 3 C57BL/6 (Janvier) mice for imaging V1 during learning and the general analysis, 8 EMX1-Cre mice (FMI mouse facility) for silencing LM before and after the task as well as for imaging V1 during learning and the general analysis, 6 Scnn1a-Cre mice for silencing layer 4 of V1 during the behaviour and 4 EMX1-Cre mice for silencing LM during the behaviour. Mice were housed on a reverse light cycle (12/12 h light/dark) and were 2–7 months old at the start of the experiments.

### Viruses

For two-photon calcium imaging, we used AAV2/9.hSyn-jGCaMP8m (IOB Complex Viruses Platform and FMI Vector Core Facility) and AAV2/9.hSyn-jGCaMP8f (FMI Vector Core Facility; Zhang et al., 2023). Results were similar with the two indicators and data were pooled. For optogenetic silencing, we used the soma-targeted anion channelrhodopsin AAV2/9-CAG-DIO-NLS-mRuby3-IRES-eGtACR1-ST (IOB Complex Viruses Platform; Mahn et al., 2018). Approximately 60 nl were injected per site and depth: 3–6 sites in V1 (GCaMP8m/f; 2 depths between 350 and 150 μm below the pial surface), 1 site in LM (equal parts of GCaMP8m and eGtACR1; 4 depths between 650 and 150 μm) and, for layer 4 silencing, 3-6 sites in V1 of Scnn1a-Cre mice (eGtACR1; between 500 and 150 μm).

### Surgery

Mice were anaesthetized with a mixture of fentanyl (0.05 mg/kg), medetomidine (0.5 mg/kg) and midazolam (5.0 mg/kg). Body temperature was kept constant, the eyes were protected with ointment (Hylo-night, Hylo) and the skin was disinfected with povidone iodine (Betadine). A craniotomy (4–4.5 mm diameter) was made over the right visual cortex, sealed with a glass coverslip using cyanoacrylate glue (Ultra Gel, Pattex), and a headplate was attached with dental cement (Superbond, C&B). Anaesthesia was reversed with flumazenil (0.5 mg/kg) and atipamezole (2.5 mg/kg). After a recovery period and the acquisition of intrinsic imaging maps, mice were anesthetized with the same mixture described above and the glass coverslip was removed with a drill to expose the brain for viral injections, targeted to primary visual cortex and the higher visual area LM identified by intrinsic imaging. The dura was removed, and the viral solutions were injected using a glass pipette and a pressure injection system.

### Behavioural monitoring

All recordings were made in head-fixed mice free to run on an air-supported spherical treadmill or a 3D printed running wheel, after 3–5 days of habituation to the setup. We recorded the position of the left eye with a CMOS camera (DMK23UM021, Imaging Source; 50 mm lens, M5018-MP, Moritex), the running speed with an optical mouse (G500, Logitech) or a rotary encoder (for the 3D printed running wheel), and the general behaviour with a webcam (LifeCam Cinema 720p HD, Microsoft).

### Visual stimulation

Natural movies, masked natural movies and the receptive field mapping used to place them were generated with the Psychophysics Toolbox (Brainard, 1997) in MATLAB (MathWorks) and presented 17.5 cm from the left eye on a gamma-corrected LED-backlit LCD monitor (DELL; mean luminance 20 cd/m^2^; 110° × 75° of visual field). All other stimuli and the virtual reality were projected (Samsung SP-F10M) onto a toroidal screen covering 200° × 90° of the visual field using a previously published virtual environment (Leinweber et al., 2014). Monitor and projector were synchronized to the turnaround points of the resonant scanner to avoid light leak (Leinweber et al., 2014). Gratings had a spatial frequency of 0.04 cycles per degree and a temporal frequency of 2 Hz.

*Intrinsic imaging:* To estimate the location of higher visual areas using intrinsic imaging, we presented a flickering checkerboard bar (5° width) on a black background, slowly drifting (10°/s) in one of the cardinal directions (30 to 60 trials per direction).

*Receptive field mapping:* stimuli consisted of 20° grating patches on a grey background, centres spaced by 15°, presented for 2 s (four cardinal directions, 0.5 s each; 5 trials per position), presented on either the toroidal screen or on the flat monitor.

*Size tuning:* classical (grating patches) and inverse (gratings with a grey disc) stimuli of 4 or 5 sizes (5°, 10°, 20°, 35° and 50° or the same without the 10°) and a full-field grating, centred on the classical receptive field of the imaged population. Each size and stimulus type was presented at 8 directions (1 s stimulus, 3 s grey; up to 12 trials), except for a subset of experiments where only 1 direction (horizontal drifting down) was presented for the inverse and full-field stimuli. In mice expressing eGtACR1, LM was silenced on randomly interleaved trials, effectively doubling the number of acquired trials.

*Silencing strength:* in the cohorts silenced during training to estimate the strength of silencing on grating stimulation, classical gratings of 5 sizes (5°, 10°, 20°, 35° and 50°) were presented at 4 cardinal orientations with and without silencing on randomly interleaved trials before and after learning; light was turned on 1 s before the visual stimulus.

*Virtual reality for training:* the virtual corridor had black walls covered with white dots whose motion was coupled to locomotion. On the left side, a 50° grey patch that was not coupled to locomotion was used to present the gratings. Each trial started with a run-up corridor of variable length (adjusted to the running of the mouse), followed by a grating corridor in which the grey patch was replaced by a 50° grating drifting (not coupled to locomotion) in the rewarded (0° or 315°) or non-rewarded (315° or 0°, respectively) direction, counterbalanced across mice. For the small-patch cohort, a 10° and then a 20° grating was presented within the 50° grey patch. To test generalization (**Supplementary Figure 3**), mice trained with the 50° grating were tested in additional sessions with a 20° grating patch or with a 20° inverse grating (the 50° grating with a central 20° grey disc).

*Natural movies:* stimuli consisted of 16-s snippets of natural movies (Life of Mammals, BBC) interleaved with 3 s of grey screen (10 trials, or 20 trials when LM was silenced). On silencing trials, the light was on during a 1 s pre-stimulus baseline and during the entire movie.

*Masked natural movies:* the same movie was presented full-field, only within a 20° disc centred on the receptive field of the imaged population (classical-masked), or everywhere except within this disc (inverse-masked), randomly interleaved with a grey screen.

### Learning task

The task was a go/no-go orientation discrimination task in the virtual corridor. Mice were food restricted for 4–6 days before training (body weight > 85% of initial weight) and habituated for 3–5 days during which they received random rewards (soy milk, SMA Wysoy or 7% sucrose water) through a lick spout. Visual response properties were then measured (‘pre-learning’). Control mice continued the habituation protocol (random rewards, grey screen) for 8–9 sessions before the second measurement. Mice of the task cohorts were first trained to detect the rewarded grating; the non-rewarded grating was then introduced at a low frequency and subsequently presented as often as the rewarded grating. A trial was a hit if the first lick after grating onset occurred at least 200 ms after onset and before the automatic reward, and a false alarm if the first lick in the non-rewarded corridor occurred between 200 ms and 2.5 s after grating onset. False alarms were not punished. Performance was quantified as dʹ = Z(hit rate) − Z(false-alarm rate), with a log-linear correction of the rates (Hautus, 1995), as the mean of 1,000 bootstrap resamples of the trials of each session. Sessions with 15 or fewer non-rewarded trials, or with more than three times as many rewarded as non-rewarded trials, were excluded. Mice had one session per day (occasionally two for the small-patch cohort) and were trained for 7–24 days per training type. Mice reaching dʹ > 1.5 were considered to have learned the task; the others are referred to as slow learners. Visual response properties were then measured again (‘post-learning’). Task performance of each mouse (**Figure 1h**) was the bootstrapped dʹ of its session with the highest dʹ.

*Silencing during the task:* in the LM- and layer 4-silencing cohorts, on a day of an optogenetic test, a first session was acquired without optogenetic manipulation. A second session was then acquired in which the light was delivered on every trial (light onset slightly before the grating onset, and on for 3 seconds). Hit rate, false-alarm rate and dʹ were computed separately for control and silencing trials of each session; consecutive sessions were pooled for some mice to obtain enough silencing trials (session groups). Trials with a first lick within 200 ms of grating onset were excluded, and false alarms were counted up to 3 s after onset (to match the duration of the optogenetic manipulation). Session groups were assigned to early (1.5 ≤ dʹ < 2.5 on control trials; if a mouse had no such group, the optogenetic session with the maximal performance below 1.5 was included) or late (dʹ ≥ 2.5) learning.

### Intrinsic optical imaging

Mice were sedated with chlorprothixene (0.7 mg/kg) and lightly anaesthetized with isoflurane (0.5–1% in O_2_). Rectal temperature was kept at 37 °C. Visual cortex was illuminated with 625 nm light (two M625F2 LEDs and 1.5 mm fibres, FP1500URT, Thorlabs) and the signal was recorded with a camera (DMK23UM021, Imaging Source) through a bandpass filter (700/13 nm BrightLine HC, Semrock) using custom software in LabVIEW (National Instruments).

### Two-photon calcium imaging

Imaging was performed with a custom-built resonant-scanner-based (8 kHz) two-photon microscope controlled by published software (Leinweber et al., 2014) written in LabVIEW. Up to 4 planes spaced by 20 µm were acquired by moving the 16× objective (Nikon) with a piezo element (Pifoc, Physik Instrumente), resulting in 10 Hz per plane for 4 planes (40 Hz in total). For some of the LM neurons and L4 neurons imaging, a single plane (40 Hz) or 2 planes (20 Hz per plane) were acquired instead. The excitation light source was a Ti:sapphire laser (Chameleon Ultra II, Coherent) at 910 nm, with less than 30 mW under the objective.

### Optogenetics

The inhibitory opsin eGtACR1 was activated with a 637 nm laser or a 594 nm laser (Obis, Coherent) synchronized to the turnaround points of the resonant scanner. Light was delivered through an optical fibre placed above LM (30 mW) or through the objective for LM or L4 (25/30 mW).

### Data analysis

All data were analysed with custom-written code in MATLAB (MathWorks).

*Trial selection:* running strongly modulates visual responses in V1 (Keller et al., 2012; Niell and Stryker, 2010; Saleem et al., 2013). Outside the task, we therefore included only trials in which the mouse ran during less than half of the stimulus presentation. For each mouse and recording, the running-speed threshold was set to the lowest value (0.5–30 cm s^−1^) that retained at least 5 trials per stimulus (size tuning) or 8 trials per condition (natural and masked movies).

*Intrinsic optical imaging maps:* maps of visual cortex were obtained from the temporal phase of the Fourier component as previously described (Garrett et al., 2014; Keller et al., 2020b).

*Two-photon calcium imaging:* data were analysed as described previously (Keller et al., 2020b). Briefly, frames were registered (Leinweber et al., 2014), regions of interest were selected manually on mean and maximum projections, and ΔF/F was computed from the mean fluorescence of each region (Keller et al., 2020b). Responses were baseline subtracted (1 s before stimulus onset; for the estimation of the visual evoked reduction by silencing in LM and L4, a baseline of 0.2 s before visual presentation onset was used instead to ensure a stable baseline under optogenetic silencing).

*Response amplitude and responsiveness:* the response amplitude was the mean ΔF/F during the stimulus (1 s for gratings, 16 s for movies) and, for the task, during the first 1 s after grating onset. A neuron was responsive to a stimulus if its combined z-score (mean across trials of the response divided by the baseline s.d., multiplied by the square root of the number of trials) exceeded 2.58 (P < 0.01). Unless stated otherwise, we included neurons responsive to the 20° classical or the 20° inverse stimulus (any direction) before or after learning.

*Receptive field alignment:* receptive field centres were estimated by fitting a two-dimensional Gaussian to the responses to the grating patches. Neurons were included if the centre of their feedforward receptive field was within 10° of the centre of the size-tuning stimuli before or after learning. For natural-movie analyses, we required that the receptive field centre measured on the flat monitor was within 10° of the mean centre of all neurons of the mouse, before and after learning, and that the 20° disc and the 50° annulus centred on it lay entirely on the screen; for masked movies, we required the centre to be within 10° of the mask centre before and after learning.

*Changes with learning:* for responses during the task (**Figure 1b,c**), responses to the rewarded and non-rewarded gratings were averaged and compared between the first and the last session of the first continuous block of task sessions; the reduction was computed for each mouse as the change in mean response relative to the first session. Outside the task, we computed for each neuron the difference between post- and pre-learning responses to the 20° classical (Δclassical) and the 20° inverse (Δinverse) stimulus at the rewarded orientation (or non rewarded orientation when only 1 orientation was mapped for inverse) (**Figure 1d–f; Supplementary Figure 2a–d**). Because classical responses decreased at all orientations, whereas inverse responses were retuned towards the rewarded orientation (**Figure 2b**), the relationship with performance (**Figure 1h**) and the comparisons between cohorts in **Supplementary Figure 2e–l** used Δinverse at the rewarded orientation and Δclassical at the orthogonal orientation. This ensured the comparison between learning changes and a habituated orientation not used during the task. For **Figure 1h**, we averaged this difference across the neurons of each mouse and computed the Pearson correlation with performance across mice (mice silenced during training and mice re-trained with the 20° patch were excluded).

*Orientation tuning:* responses to the two directions of an orientation were averaged. The preferred orientation was the orientation with the largest response, and the orientation selectivity index (OSI) was computed as described (Keller et al., 2020b); neurons with OSI > 0.3 were considered tuned. Shifting neurons (**Figure 2f; Supplementary Figure 4a,c**) were tuned before learning and changed their preferred orientation to the given orientation after learning; their number was expressed as a fraction of the neurons tuned before learning.

*Effect of LM silencing on grating responses:* the effect of silencing was the difference between the mean responses on control and silencing trials (control − silencing). For each orientation (**Figure 2i; Supplementary Figure 6a–c**), we computed this effect at 20° before and after learning for neurons responsive to the respective stimulus in both sessions and quantified its learning-induced change; the best orientation was the orientation with the largest control response in each session. For full-field gratings (**Supplementary Figure 6c**), we included neurons with a positive full-field response before and after learning. For **Supplementary Figure 1**, responses were averaged over orientations and taken at the size eliciting the largest control response, before learning, in neurons with a significant inverse response at a size smaller than full field (bootstrap of trial responses against 0, P < 0.05). The modulation index was (silencing − control)/(silencing + control); values beyond ±1, which arise from responses close to 0, were set to ±1.2.

*Retuning and LM dependence (**Supplementary Figure 7**):* to avoid circularity, groups and effects were estimated on separate trials. In each of 10,000 draws, one control trial per direction and session was held out; the preferred orientation and OSI were computed on the remaining trials, and a neuron was classified as shifting if OSI > 0.3 in either session, its preferred orientation was not the rewarded orientation before learning and was the rewarded orientation after learning. The effect of LM silencing at the preferred orientation of each session was computed from the held-out trial. Each neuron contributed to each group in proportion to the number of draws assigned to it (neurons with at least 2 control trials per direction in both sessions; due to running exclusion, see *Trial selection*). For the comparison across mice, we included mice with an effective number of at least 5 neurons per group.

*Orientation content of natural movies:* Orientation content was computed for positions on a 1° grid covering the screen. For each position and movie frame, the frame was restricted to a 20° disc (feedforward receptive field) or to a 50° annulus with a 20° inner diameter (feedback receptive field) centred on that position, with edges smoothed by a Gaussian (s.d. 0.7°). Each restricted frame was filtered with Gabor filters of 4 orientations (0°, 45°, 90° and 135°; wavelength 2.5°, 0.4 cycles per degree; Kay et al., 2008; Yoshida and Ohki, 2020). Filter magnitudes below 10% of the maximum across pixels and orientations were set to 0 to exclude weak responses from flat parts of the image, and the remaining magnitudes were summed per orientation and expressed as a percentage of the total. Each neuron was assigned the values of the grid position closest to its receptive field centre, measured on the flat monitor. Imaging frames with more than 40% of a given orientation were considered of high content and frames with less than 20% of low content (25% corresponding to equal content of the four orientations). Orientation content was averaged within each imaging frame (10 Hz), and responses were taken with a delay of 300–400 ms (mean ΔF/F over the 3rd and 4th imaging frame after each movie frame) to account for the response latency and the kinetics of the calcium indicator. For each neuron, the response during high-content epochs was normalized by subtracting the response during low-content epochs of the same orientation and receptive field, and the learning-induced change was the post − pre difference of this normalized response (**Figure 2k,l**). For **Figure 2m** and Supplementary **Figure 6d**, we computed the learning-induced change in the effect of LM silencing (control − silencing) on these normalized responses.

*Feedback dependence of natural-movie responses:* the effect of LM silencing on each neuron was the difference between its mean responses to the movie on control and silencing trials. A neuron had an increasing feedback dependence if the post − pre change in this effect was at least 0.5 times the trial-to-trial s.d. of its control responses (averaged over sessions), and a stable feedback dependence if the absolute change was smaller than this value. For these neurons, we quantified the post − pre change in the mean movie response and the correlation between the trial-averaged pre- and post-learning responses (mean across 10,000 bootstrap resamples of trials; **Supplementary Figure 8d,e**).

*Excited and suppressed neurons:* after learning, among neurons preferring the rewarded orientation at full field, we defined neurons excited by the rewarded full-field grating (mean response over the stimulus significantly > 0) and suppressed by it (at least one imaging frame between 0.3 and 1 s significantly < 0, with a negative mean over the significant frames), using one-sided bootstrap tests on the pooled control and silencing trials (10,000 resamples, P < 0.05, at least 4 trials). Neurons meeting both criteria were excluded. The effect of LM silencing was computed over the whole stimulus (excited neurons) or over the significant frames (suppressed neurons; **Supplementary Figure 8f,g**).

*Similarity of full-field, classical and inverse tuning:* we included neurons with at least 2 trials per direction (due to running exclusion, see *Trial selection*) for the classical, inverse and full-field stimuli before and after learning (**Figure 3a–d**). To test whether learning-induced changes in full-field responses follow those in classical or inverse responses (**Figure 3b,c**), we computed for each neuron and each of the 8 directions the change in response with learning (post − pre). For each neuron and stimulus, we removed the part of this change that could be explained by a uniform shift or scaling of the pre-learning tuning curve (linear regression on the pre-learning tuning), so that only changes in the shape of tuning were kept. To focus on neuron-specific changes beyond the orientation-specific changes shared across the population (**Figure 2**), we also subtracted, at each direction, the mean change across all neurons of the same mouse. The relationship between full-field and classical or inverse changes was quantified as the slope of a least-squares regression through the origin, computed on all neurons and directions pooled (**Figure 3c**, left, displayed in quartile bins of the change in the classical or inverse response) and for each mouse separately (**Figure 3c**, right). To compare tuning shapes before and after learning (**Figure 3d**), we computed for each neuron the Pearson correlation between its full-field tuning curve and its classical or inverse tuning curve. Correlation coefficients were Fisher z-transformed before averaging and statistical testing.

*Masked natural movies:* we included neurons whose receptive field centre was within 10° of the mask centre before and after learning and that met the inclusion criteria for natural movies (**Figure 3e–g**). For each neuron and session, responses were averaged across trials, giving one 16-s trace per stimulus (classical-masked, inverse-masked and full-field movie; 10 Hz). To estimate how much each receptive field contributed to the full-field response, we modelled the full-field trace as a weighted sum of the classical-masked and inverse-masked traces, F(t) = β_0_ + β_cla_ C(t) + β_inv_ I(t), and estimated the weights by least-squares linear regression on all frames with valid data for the three stimuli (at least 20 frames). We then compared the difference between the inverse and classical weights (β_inv_ − β_cla_) before and after learning (**Figure 3f**). Because the classical-masked and inverse-masked responses can be correlated, the two weights are not independent and depend on response amplitude. As a complementary measure, we therefore computed the Pearson correlation of the full-field trace with each masked trace separately (at least 10 valid frames) and quantified its change with learning (post − pre; **Figure 3g**).

*Silencing strength and behaviour:* the silencing strength in LM or layer 4 was the mean difference between control and silencing responses to the largest grating of the size-tuning series (corresponding to the size used during the task), across all neurons of the imaging site. Behavioural effects of silencing were computed as the difference between silencing and control trials for each session group (**Figure 4c,f; Supplementary Figure 9b,e**). To test whether the change in behavioural effect between early and late learning could be explained by a change in silencing strength (**Supplementary Figure 9c,f**), we computed for each mouse the ratio of post- to pre-learning silencing strength and predicted the early effect by dividing the late effect by this ratio, and the late effect by multiplying the early effect by this ratio. We also split session groups at the median silencing strength across mice and time points.

*Statistics:* we used hierarchical bootstrapping (Saravanan et al., 2020) to account for the nested structure of the data. Bootstrap samples were generated by resampling mice with replacement and then neurons within each resampled mouse (10,000 resamples; for behavioural data, mice and then session groups). For paired comparisons and comparisons against 0, P values were computed from the distribution of bootstrap means (or of bootstrap differences); for unpaired comparisons, from the distribution of differences between the bootstrap means of the two groups. Tests were one-sided when a direction was predicted before the experiment, and two-sided otherwise (twice the smaller tail). One-sided tests were used in three cases: (1) for changes in feedforward-driven (classical) and feedback-driven (inverse) responses with learning, predicted by predictive-coding accounts and previous work to decrease and increase, respectively (Keller and Mrsic-Flogel, 2018; Makino and Komiyama, 2015), including comparisons between cohorts in the order predicted by task performance (**Figures 1e,f; Supplementary Figure 2**); (2) for the reduction of responses by optogenetic silencing in the silenced area and of inverse responses by LM silencing (Keller et al., 2020b) (**Supplementary Figures 5, 6a and 9a,d**); and (3) for changes in LM dependence and natural-movie responses, whose direction at each orientation was predicted from the learning-induced changes in grating responses (**Figure 2b**): an increase for the rewarded orientation, a decrease for the orthogonal orientations, and larger changes in the feedback than in the feedforward receptive field and for the rewarded than for the orthogonal orientation (**Figure 2i,k–m; Supplementary Figure 6a**). All other tests, including those for the non-rewarded orientation, classical and full-field silencing effects, behavioural effects of silencing and comparisons between cohorts with similar performance, were two-sided. Fractions of neurons per mouse (**Figure 2f,g; Supplementary Figures 4 and 7b**) were compared with paired t-tests across mice, behavioural performance in Supplementary Figure 3 with t-tests, and task performance was related to the change in responses with a Pearson correlation across mice (**Figure 1h**), all two-sided. No correction for multiple comparisons was applied. Significance is indicated as ns (P ≥ 0.05), *P < 0.05, **P < 0.01 and ***P < 0.001. Exact P values, the sidedness of each test and numbers of neurons and mice are listed in **Supplementary Table 1**.

